# Source-dependent immunomodulatory effects of fungal α-(1→3)-glucan-derived oligosaccharides in *Galleria mellonella*

**DOI:** 10.64898/2026.12.08.772321

**Authors:** Sylwia Stączek, Agnieszka Zdybicka-Barabas, Adrian Wiater, Paweł Mak, Iwona Wojda, Małgorzata Cytryńska

**Affiliations:** Department of Immunobiology, Institute of Biological Sciences, Faculty of Biology and Biotechnology, Maria Curie-Skłodowska University, Akademicka 19 St., 20-033 Lublin, Poland; (S.S.); (A.Z.-B.); (I.W.); (M.C.); Department of Industrial and Environmental Microbiology, Institute of Biological Sciences, Faculty of Biology and Biotechnology, Maria Curie-Skłodowska University, Akademicka 19 St., 20-033 Lublin, Poland; (A.W.); Department of Analytical Biochemistry, Faculty of Biochemistry, Biophysics and Biotechnology, Jagiellonian University, Gronostajowa 7 St., 30-387 Krakow, Poland; (P.M.)

**Keywords:** insect innate immunity, *Galleria mellonella*, fungal cell-wall glucans, α-(1→3)- glucan, α-(1→3)-D-glucooligosaccharides, gene expression, antimicrobial peptides, phenoloxidase

## Abstract

Although fungal α-(1→3)-glucan is recognised by the insect immune system, little is known about the immunomodulatory activity of its oligosaccharide derivatives. Here, we compared immunomodulatory properties of the α-(1→3)-D-glucooligosaccharide (GOS) preparations obtained from *Aspergillus niger* (GOS An), *Fomitopsis betulina* (GOS Fb) and *Laetiporus sulphureus* (GOS Ls) using *Galleria mellonella* as an invertebrate model. Larvae were injected with 5 µg or 50 µg of each preparation, and dose-, time- and source-dependent effects on phenoloxidase, lysozyme, antibacterial and antifungal activities in haemolymph were determined. Changes in haemolymph chromatographic profiles and antimicrobial peptide abundance as well as fat-body antimicrobial peptides (AMPs) genes expression were also examined. Although all three preparations induced alterations in antibacterial and lysozyme activities, GOS Fb and GOS Ls elicited stronger and more sustained responses than GOS An and were the only preparations to induce detectable antifungal activity in haemolymph. The strongest antibacterial response was detected 24 h after administration of 50 µg GOS Fb and it was 8.7-fold higher than that in the glucose control. GOS Fb and GOS Ls significantly increased the relative haemolymph levels of six of the seven analysed defence peptides, including proline-rich peptide 1 and 2 (Pro1 and Pro2), anionic peptide 1 (AN1), galiomicin (*Galleria* defensin), and lysozyme. They also increased the expression of most AMP genes, with GOS Fb inducing the strongest response, including an approximately 16- to 17-fold increase in *gallerimycin* expression. Phenoloxidase activity in haemolymph showed complex biphasic changes, indicating differential regulation of the melanisation and AMP-based responses. Pre-treatment with GOS Fb significantly delayed mortality of *G. mellonella* larvae following a lethal *Candida albicans* challenge, whereas neither GOS Fb nor GOS Ls reduced fungal viability *in vitro*. Our results indicate that α-(1→3)-D-glucooligosaccharides can be recognised by innate immune system and can activate humoral immune response mechanisms in *G. mellonella*. These findings demonstrate that fungal α-(1→3)-glucan-derived oligosaccharides act as source-dependent immunomodulators and identify GOS Fb as a promising carbohydrate-based immunostimulant.

## 1. Introduction

Insects provide useful whole-organism systems for research on host-pathogen interactions, including recognition of pathogen-associated molecular patterns (PAMPs) by pattern recognition receptors (PRRs). This is because they rely exclusively on innate immunity mechanisms, combining cellular reactions mediated by haemocytes with inducible humoral defences (Lemaitre and Hoffmann, 2007). Although insect and vertebrate immunity differs, both share evolutionarily conserved signalling components and functional parallels, including the Toll/Toll-like receptors and elements of the IMD/TNF-NF-κB signalling axis (Lemaitre and Hoffmann, 2007; Stokes et al., 2015).

The greater wax moth *Galleria mellonella* (Lepidoptera: Pyralidae) is particularly suitable insect model for such studies: *G. mellonella* larvae are inexpensive, easy to handle, and tolerate incubation at temperatures up to 37°C. These advantages, together with a well-characterised innate immunity mechanisms, have established *G. mellonella* as a widely used model for investigating microbial virulence, host-pathogen interactions, and the activity of antimicrobial and immunomodulatory compounds (Tsai et al., 2016; Wojda et al., 2020; Wright and Kavanagh, 2022).

The humoral immune response of *G. mellonella* includes the inducible synthesis of antimicrobial peptides (AMPs), lysozyme activity and activation of the prophenoloxidase (proPO) system. The antimicrobial repertoire of this insect comprises cecropins, defensin-type peptides (gallerimycin and galiomycin), proline-rich peptide 1 and 2 (Pro1, Pro2), anionic peptide 1 and 2 (AN1, AN2), apolipophorin-derived peptides, moricins, and lysozyme, which collectively provide partially overlapping antibacterial and antifungal activities (Cytryńska et al., 2007; Brown et al., 2009; Zhou et al., 2024). The composition of this repertoire depends on the eliciting agent, and fungal and bacterial challenges may induce distinct combinations of these immune effectors (Mak et al., 2010; Dekkerová-Chupáčová et al., 2018). In parallel, conversion of proPO into active phenoloxidase (PO) promotes melanin formation at sites of injury and/or infection and generates reactive intermediates that contribute to pathogen containment and killing; because excessive activation may damage host tissues, the proPO system is tightly regulated (González-Santoyo and Córdoba-Aguilar, 2012; Smith et al., 2022; Zdybicka-Barabas et al., 2025).

Recognition of fungal PAMPs, i.e., cell wall carbohydrates, is mediated by PRRs, with β-(1→3)-glucans representing well-characterised ligands of insect β-(1→3)-glucan recognition proteins (β-GRPs) and Gram-negative bacteria-binding proteins (GNBPs) that contribute to Toll-dependent immune activation (Rao et al., 2018; Han et al., 2020). Other family of PRRs comprise lectins, including C-type lectins (CTLs) and galectins (GALEs), which are carbohydrate-binding glycoproteins. They can recognise and selectively bind to specific sugar structures of bacterial, fungal, viral or parasite carbohydrates and are involved in pattern recognition, proPO system activation, agglutination, opsonization, phagocytosis, nodule formation, and encapsulation (Xia et al., 2018; Lin et al., 2020; Chen et al., 2021; Ming et al., 2024).

Cell wall β-(1→3)-glucan is considered the primary fungal PAMP recognised by insect immune system (Takahasi et al., 2009; Adachi et al., 2019; Lin et al., 2020). Both the length of the polysaccharide chain and the presence of glycosidic linkages other than the β-(1→3)-type, as, for example, β-(1→6)-linkages, influence the interaction of this PAMP with its corresponding PRRs. It was demonstrated that long chain β-(1→3)-glucans are identified by GNBP3 in *Drosophila melanogaster*, while short chains fail to interact with this receptor (Mishima et al., 2009). In addition, studies of *Plodia interpunctella* β-GRP showed that increased β-(1→6) branching of laminarin impaired the formation and stability of the β-GRP-laminarin macrocomplex (Dai et al., 2013). Fungal α-(1→3)-glucan is structurally distinct from the better-characterised β-glucans, and its abundance can vary markedly among fungal species, from approximately 9% of cell-wall dry mass in *Aspergillus niger* to considerably higher proportions in some dimorphic fungal pathogens (Grün, 2003; Wiater et al., 2011; 2015). Its fine structure, including the relative contribution of α-(1→3)- and α-(1→4)-linked glucose residues and the extent of branching, may also differ between species and between fungal developmental structures (Nowak et al., 2019). Our previous work with native α-(1→3)-glucan polymer from *A. niger* cell wall revealed a complex interaction with the immune system of *G. mellonella*. The polysaccharide transiently suppressed PO activity in haemolymph, consistent with a potential role in fungal immune evasion (Stączek et al., 2020). At the same time, it was bound by several haemolymph proteins, including β-(1→3)-glucan-recognition-protein homologues, and its administration increased the expression of the antifungal peptide genes *galiomicin* and *gallerimycin* (Stączek et al., 2021). These findings indicated that fungal α-(1→3)-glucan can be recognised by the insect host immune system while exerting different effects on individual components of the immune response.

Because the fungal cell wall is a highly dynamic structure that undergoes extensive remodelling during growth, morphogenesis and adaptation to environmental and host-derived stresses, the composition and surface exposure of its polysaccharide components may change throughout fungal development and infection (Gow et al., 2017; Hopke et al., 2018). Such remodelling involves the enzymatic cleavage and re-linking of cell-wall polysaccharides and can generate soluble oligosaccharide fragments that may be released at the fungus-host interface and act as immune-active signals (Liu et al., 2023). Partial depolymerisation of α-(1→3)-glucan yields glucooligosaccharides (GOSs) that retain elements of the parent carbohydrate structure but may differ in accessibility, solubility, and biological activity. Αlpha-(1→3)-glucan-derived GOSs obtained from the polypore fungi *Fomitopsis betulina* and *Laetiporus sulphureus* have demonstrated prebiotic, antitumour and natural-killer-cell-potentiating effects in mammalian systems (Czerwonka et al., 2019; Wiater et al., 2020; Lemieszek et al., 2023; Złotko et al., 2019). Whether comparable preparations from taxonomically distant fungi are recognised as equivalent signals by the innate immune system of an invertebrate host and can activate immune response remains unknown.

In the present study, we tested the hypothesis that GOSs obtained from cell wall α-(1→3)-glucan of taxonomically distinct fungi can activate *G. mellonella* immune system and that these compounds differ qualitatively and quantitatively in their capacity to modulate insect immunity. We compared GOSs derived from the mould *A. niger* and the polypore Basidiomycetes *F. betulina* and *L. sulphureus*. Their dose-, time-, and source-dependent effects were assessed by measuring antibacterial, antifungal, lysozyme and phenoloxidase activities in *G. mellonella* haemolymph, the expression of genes encoding key antimicrobial peptides in larval fat body, and changes in the haemolymph peptide profile. Finally, we examined whether pre-treatment with the most immunostimulatory preparation could protect *G. mellonella* larvae against a subsequent lethal challenge with the opportunistic fungal pathogen *Candida albicans*, providing a whole-organism assessment of the immunomodulatory and protective potential of fungal α-(1→3)-glucooligosaccharides.

## 2. Materials and Methods

### 2.1. Production of α-(1→3)-D-glucooligosaccharide preparations

Preparations of α-(1→3)-D-glucooligosaccharides (GOSs) were obtained by partial acid hydrolysis of the α-(1→3)-D-glucans isolated from mycelium of *A. niger* CBS 554.65 (Centraalbureau voor Schimmelcultures, Utrecht, The Netherlands) and fruiting bodies of *F. betulina* and *L. sulphureus* (collected from deciduous trees grown in Lublin and environs, Poland). As demonstrated in previous studies (Wiater et al., 2011; 2015), (1→3)-linked Glc*p* was the main component of the backbone chains (84.6-91.3%) by the GC-MS analysis of permethylated alditol acetates, while (1→4)-linked Glc*p* was indicated as a minor constituent (3.0-7.2%). Moreover, small amounts of three types of doubly substituted glucose residues, i.e. →3,4)-Glc*p*-(1→; →3,6)-Glc*p*-(1→ and →4,6)-Glc*p*-(1→, were also found in the glucans structure. The methylation analyses allow a supposition that analyzed polymers composed almost exclusively of (1→3)-linked D-glucose, and the side chains are short and comprise mainly 4- and 6-linked glucose (Supplementary material Table S1).

Partial acid degradation of fungal α-(1→3)-D-glucans was carried out in 0.1 M H_2_SO_4_ for 1h at 100°C. The unhydrolyzed residues were removed by centrifugation (10 min; 12,000 rpm) and the supernatants were neutralized with CaCO_3_. After re-centrifugation, the soluble fractions of the hydrolysates were desalted (with Amberlite MB3, BDH Chemicals Ltd., Poole, UK), concentrated at 40°C using a vacuum rotary evaporator (Büchi Rotavapor R-205, Büchi Labortechnik AG, Flawil, Switzerland) and lyophilized in a freeze-dryer (Labconco, Kansas City, MI, USA). The preparations containing the mixture of α-(1→3)-D-glucooligosaccharides were analyzed by HPLC using the chromatographic system Prominence LC-20A (Shimadzu, Kyoto, Japan) connected to a refractive index detector (RID-10). The mobile phase (Milli-Q water) was run at a flow rate of 0.25 mL/min at 40°C through a Rezex RSO-Oligosaccharide Ag^+^ column (1 cm × 20 cm, Phenomenex, Torrance, CA, USA). The column was calibrated using the following sugars: ALO-3038 maltooligosaccharide standard (light corn syrup) with a degree of polymerization from 1 to 14 (Phenomenex, Torrance, CA, USA), glucose (Merck, Darmstadt Germany), nigerose (Sigma-Aldrich, St. Louis, MO, USA), as well as nigerotriose and nigerotetraose (Megazyme, Wicklow, Ireland). The hydrolysates predominantly comprised α-(1→3)-D-glucooligosaccharides (81.2-81.4%), particularly those with a Dp ranging from 2 to 9 (Supplementary material Figure S1).

### 2.2. Rearing of Galleria mellonella

Larvae of the greater wax moth, *G. mellonella* (Lepidoptera: Pyralidae), were reared at the Department of Immunobiology, Maria Curie-Skłodowska University in Lublin, Poland. The insects were maintained in darkness at 30°C on a natural diet consisting of old wax combs, as described by Stączek et al. (2020, 2021). Final-instar larvae were selected for the experiments.

### 2.3. Injection of GOSs and haemolymph collection

The *G. mellonella* larvae were assigned to experimental groups receiving GOSs obtained from *A. niger* (GOS An), *F. betulina* (GOS Fb) or *L. sulphureus* (GOS Ls). The GOS preparations were dissolved in water and injected into the haemocoel at doses of 5 µg or 50 µg per larva. The corresponding GOS concentrations were 1.67 mg/mL and 16.7 mg/mL, respectively, and the injection volume was 3 µL per larva. The preparations were injected through one of the last pair of abdominal prolegs. Control larvae were injected with 1 µg of glucose in the 5 µg GOS experiment or 10 µg of glucose in the 50 µg GOS experiment, using the same injection volume as for the GOS preparations. Non-immunised larvae (N), which did not undergo injection, constituted an additional reference group.

Haemolymph was collected at 0.25, 0.5, 1, 2, 4, 6, 8, 24, 48, and 72 h after injection. Before haemolymph collection, the larvae were chilled, and a small incision was made in the ventral cuticle. Haemolymph was collected into chilled centrifuge tubes containing a few crystals of phenylthiourea (PTU) to prevent melanisation. At each sampling time, haemolymph was collected from 10 larvae per experimental group (25 µL per larva) and pooled within the respective treatment group. The pooled haemolymph was centrifuged at 200 × *g* for 5 min to remove haemocytes. The resulting supernatant was subsequently centrifuged at 20,000 × *g* to remove the remaining cellular debris. The cell-free haemolymph was stored at -20°C.

### 2.4. Phenoloxidase activity assay

Phenoloxidase (PO) activity in cell-free haemolymph was determined spectrophotometrically using L-DOPA as the substrate, as described previously (Stączek et al., 2020). Briefly, 2 µL of tenfold-diluted haemolymph was mixed with 18 µL of Tris-HCl buffer (pH 7.4) containing 5 mM CaCl_2_. Following a 20 minutes preincubation, 180 µL of 2 mM L-DOPA prepared in 50 mM sodium phosphate buffer (pH 6.5) was added. Absorbance at 490 nm was measured at 5-min intervals for 90 min using a microplate reader (Bio-Rad). PO activity was expressed as absorbance at 490 nm (A₄₉₀), and values recorded after 0, 30, 60, and 90 min of incubation with the substrate were used for graphical presentation. Each haemolymph sample was analysed in at least three technical replicates. The entire experiment was performed at least three times using independent haemolymph pools for each experimental group and sampling time. Statistical comparisons were based on the A₄₉₀ values recorded after 90 min of incubation. At each sampling time, PO activity in larvae treated with the respective GOS preparation was compared with that in the corresponding glucose-treated control using one-way ANOVA. Data are presented as the mean ± standard deviation (SD) of three independent biological replicates.

### 2.5. Determination of lysozyme enzymatic activity in haemolymph

Lysozyme activity in the cell-free haemolymph was determined using a radial diffusion assay adapted from Stączek et al. (2020). Plates were prepared using Sörensen phosphate buffer (0.066 M KH_2_PO_4_ and 0.066 M Na_2_HPO_4_, pH 6.4) containing a suspension of freeze-dried *Micrococcus lysodeikticus* cells (0.75 mg/mL) and agarose (1%, w/v). Aliquots of 4 µL of 4-fold diluted cell-free haemolymph were applied to wells cut in the solidified medium. Egg-white lysozyme (EWL) (Sigma Aldrich, USA) solutions of known concentrations were analysed in parallel to prepare a calibration curve. The plates were incubated at 28°C for 24 h, after which the diameters of the clear zones resulting from bacterial peptidoglycan degradation were measured. Lysozyme activity was calculated from the EWL calibration curve and expressed as µg/mL of EWL-equivalent activity. The complete experiment was performed at least three times independently. At each time point, lysozyme activity was analysed using one-way ANOVA, followed by to compare each GOS-treated group with the corresponding glucose-injected control.

### 2.6. Determination of antibacterial and antifungal activities in haemolymph

The antibacterial and antifungal activities of cell-free haemolymph were determined using radial diffusion well assays, with *Escherichia coli* D31 and *A. niger* as the indicator microorganisms, respectively (Stączek et al., 2021). For antibacterial activity, agar plates with LB (Lysogeny Broth) medium supplemented with egg white lysozyme (final concentration 2.5 mg/mL) to increase assay sensitivity and log phase bacterial cells suspension (1 µL/mL) were used, while antifungal activity was tested on potato dextrose agar plates containing 5% (w/v) potato extract, 0.5% (w/v) glucose, and *A. niger* conidia at a final concentration of 0.2 × 10^6^ conidia/mL. The wells were filled in with haemolymph samples (4 µL of 4-fold diluted or 4 µL of non-diluted for antibacterial and antifungal activity, respectively) and the plates were incubated for 24 h at 37°C or 28°C for antibacterial or antifungal activity, respectively. Following incubation, the diameters of the microbial growth-inhibition zones were measured. Cecropin B and amphotericin B (Sigma-Aldrich, USA) solutions of known concentrations were analysed in parallel as reference standards for antibacterial and antifungal activity. Antibacterial activity was calculated according to the radial-diffusion model proposed by Hultmark et al. (1982). The results were expressed as µM cecropin B- or amphotericin B-equivalent activity. At each time point, antimicrobial activity was analysed using one-way ANOVA, followed by to compare each GOS-treated group with the corresponding glucose-injected control. Data are presented as the mean ± SD from two independent experiments (for a dose of 5 μg) and at least three (for a dose of 50 μg). Differences were considered statistically significant at *p* < 0.05. Statistical analyses were performed using TIBCO Statistica, version 13.3.

### 2.7. Analysis of haemolymph polypeptide profiles by Tris-tricine SDS-PAGE

Protein and peptide profiles in the methanolic extracts of *G. mellonella* haemolymph were analysed by Tris-tricine SDS-PAGE according to Schägger and von Jagow (1987). Extracts were prepared from 5 µL of pooled cell-free haemolymph collected from non-immunised larvae and at different time points after immunisation. Methanolic extracts were prepared according to Stączek et al. (2021). Cell-free haemolymph was diluted tenfold with an extraction solution containing methanol, glacial acetic acid, and water at a ratio of 90:1:9 (v/v/v). The samples were centrifuged at 20,000 × *g* for 30 min at 4°C. The resulting supernatants, containing peptides and proteins with molecular masses below approximately 30 kDa, were transferred to clean microcentrifuge tubes and lyophilised. Following lyophilisation, each extract was reconstituted in 20 µL of Tris-tricine sample buffer containing 50 mM Tris-HCl (pH 6.8), 12% (v/v) glycerol, 4% (w/v) SDS, 2% (v/v) 2-mercaptoethanol and 0.01% (w/v) Coomassie Brilliant Blue G-250. Aliquots of the reconstituted extracts were loaded onto the gels together with Polypeptide SDS-PAGE Molecular Weight Standards (Bio-Rad). Electrophoresis was performed using separate anode and cathode buffers at 30 V for the first hour and subsequently at 90 V until the migration front reached the bottom of the separating gel.

Following electrophoresis, the gels were fixed for 30 min in a solution containing 50% methanol and 10% acetic acid. They were subsequently stained for 1 h with 0.025% Coomassie Brilliant Blue G-250 prepared in 10% acetic acid. The gels were destained in 10% acetic acid for 5 min and then washed with deionised water. Apparent molecular masses were estimated by comparison with the molecular-weight standards. The polypeptide profiles were evaluated qualitatively by comparing GOS-treated samples with the corresponding glucose controls, with particular attention paid to additional bands migrating below the 6.5 kDa marker.

### 2.8. Analysis of antimicrobial peptide levels in *G. mellonella* haemolymph

Antimicrobial peptide levels were analysed in delipidated methanolic extracts obtained from haemolymph collected 24 h after GOSs (50 µg) or glucose (10 µg) injection (within each experimental group, haemolymph from 10 larvae was combined into a single pool). The lyophilised extracts obtained as described in subsection 2.7. were dissolved in 0.1% aqueous trifluoroacetic acid (TFA). Lipids were removed by mixing each extract with an equal volume of *n*-hexane, followed by centrifugation at 20,000 × *g* for 15 min at 4°C. The upper organic layer was discarded. A volume of ethyl acetate equal to the previously used volume of *n*-hexane was added to the lower layer. After mixing, the samples were centrifuged again at 20,000 × *g* for 15 min at 4°C. The upper layer was removed, whereas the lower layer was transferred to a clean microcentrifuge tube and lyophilised. The obtained dry and deprived of lipids hemolymph extracts were dissolved in solvent A (0.1% v/v TFA, in water), centrifuged at 20 000 × g for 15 min at room temperature, and analyzed in 40-µL aliquots by RP-HPLC (reversed-phase high-performance liquid chromatography) using an UltiMate 3000 system (Thermo, Waltham, MA, USA) equipped with a Discovery Bio Wide Pore C18 column (4.6 × 250 mm; Sigma-Aldrich, St. Louis, MO, USA). Separations were performed at 40°C using a biphasic gradient of solvent A (as described above) and solvent B (0.07% TFA in 80% acetonitrile, both v/v), with the proportion of solvent B increasing from 20% to 67% over 45 min. The flow rate was maintained at 1.0 mL/min, and absorbance was monitored at 220 nm. Peptide and protein peaks in the resulting chromatograms were integrated, and the data were compiled and expressed as peak areas measured at 220 nm. To identify the polypeptides present in the respective peaks, the fractions were separated by SDS-PAGE as described above, and electrotransferred onto a polyvinylidene difluoride (PVDF) membrane. The membrane was subsequently stained with Coomassie Brilliant Blue, and the polypeptides were subjected to N-terminal sequencing using an automated protein sequencer (PPSQ-31A, Shimadzu, Kyoto, Japan).

Relative peptide levels are presented as the mean ± SD from three independent experiments (n = 3 independent haemolymph pools per experimental group). For each peptide, the GOS Fb- and GOS Ls-treated groups were compared separately with the glucose-injected control using two-tailed Welch’s *t*-tests for independent samples. The non-immunised group was included as an additional reference and was not included in the GOS-versus-glucose comparisons. The resulting *p*-values were adjusted using the Benjamini-Hochberg procedure to control the false discovery rate. Differences were considered statistically significant at *p* < 0.05. Welch’s *t*-tests were performed using TIBCO Statistica, version 13.3, and the Benjamini-Hochberg adjustment was calculated in Microsoft Excel.

### 2.9. Dissection of fat bodies, RNA isolation and RT-qPCR

Fat bodies were collected from *G. mellonella* larvae at 5 h and 8 h after injection with 50 µg of GOS derived from *F. betulina* (GOS Fb) or *L. sulphureus* (GOS Ls) or with 10 µg glucose (control) dissolved in 3 µL of water. The larvae were chilled on ice and fat bodies were isolated under ice-cold Ringer’s solution (172 mM KCl, 68 mM NaCl, 5mM NaHCO_3_, pH 6.1, osmolarity 420 mOsm) (Zdybicka-Barabas et al., 2015). Fat bodies from five larvae of the same treatment group and sampling time were pooled, frozen in liquid nitrogen, and stored at -80°C until RNA isolation.

Total RNA was isolated using the GenElute Mammalian Total RNA Extraction Kit (Sigma-Aldrich, St Louis, MO, USA), according to the manufacturer’s instructions. Residual genomic DNA was removed using the TURBO DNA-free Kit (Thermo Fisher Scientific, Waltham, MA, USA). First strand cDNA was synthesized from 1 µg of total RNA using random hexamer primers and the High-Capacity cDNA Reverse Transcription Kit (Applied Biosystems, Carlsbad, CA, USA).

Quantitative real-time PCR was performed using a StepOnePlus Real-Time PCR System (Applied Biosystems) and 5 µL qPCR master mix in a final reaction volume of 10 µL. The expression of genes encoding cecropin, gallerimycin, galiomicin, lysozyme and anionic peptide 2 (AN2), as well as the common transcript encoding proline-rich peptides 1 and 2 (Pro1 and Pro2), anionic peptide 1 (AN1) and a heliocin-like peptide, was analysed. The gene encoding ribosomal protein S7e, whose expression remained stable under the experimental conditions, was used as the reference. The relative gene expression was calculated taking into account the reaction efficiency (which was above 90% for all primers) (Livak and Schmittgen, 2001; Pfaffl, 2001). The primer sequences are presented in Table 1.

**Table 1.**
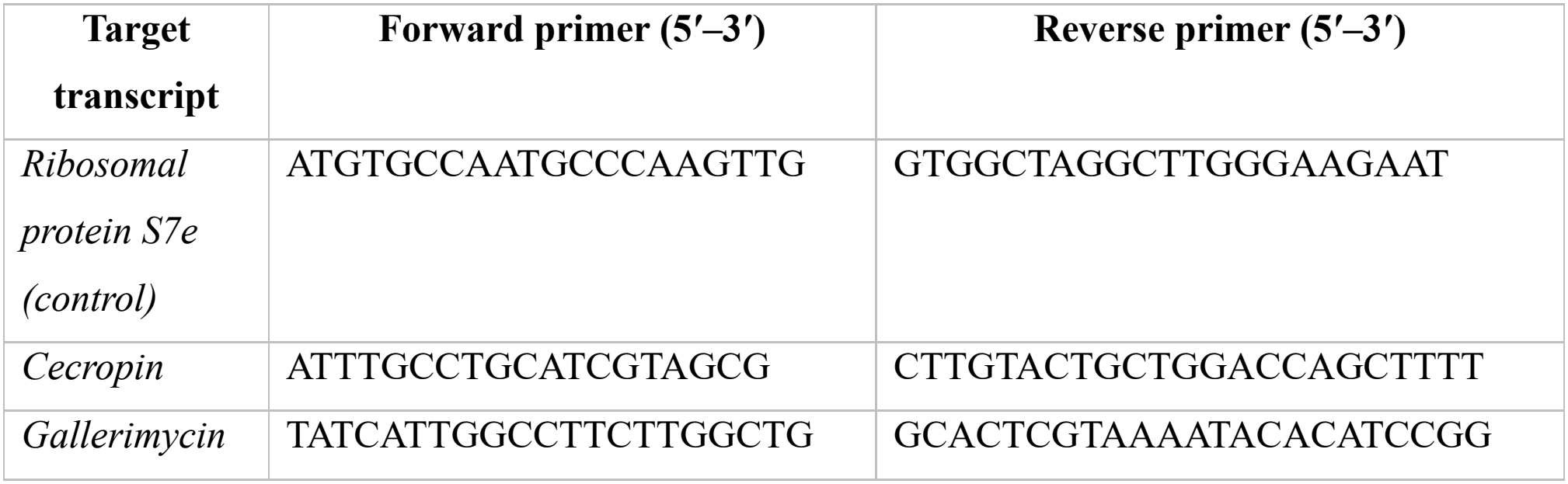
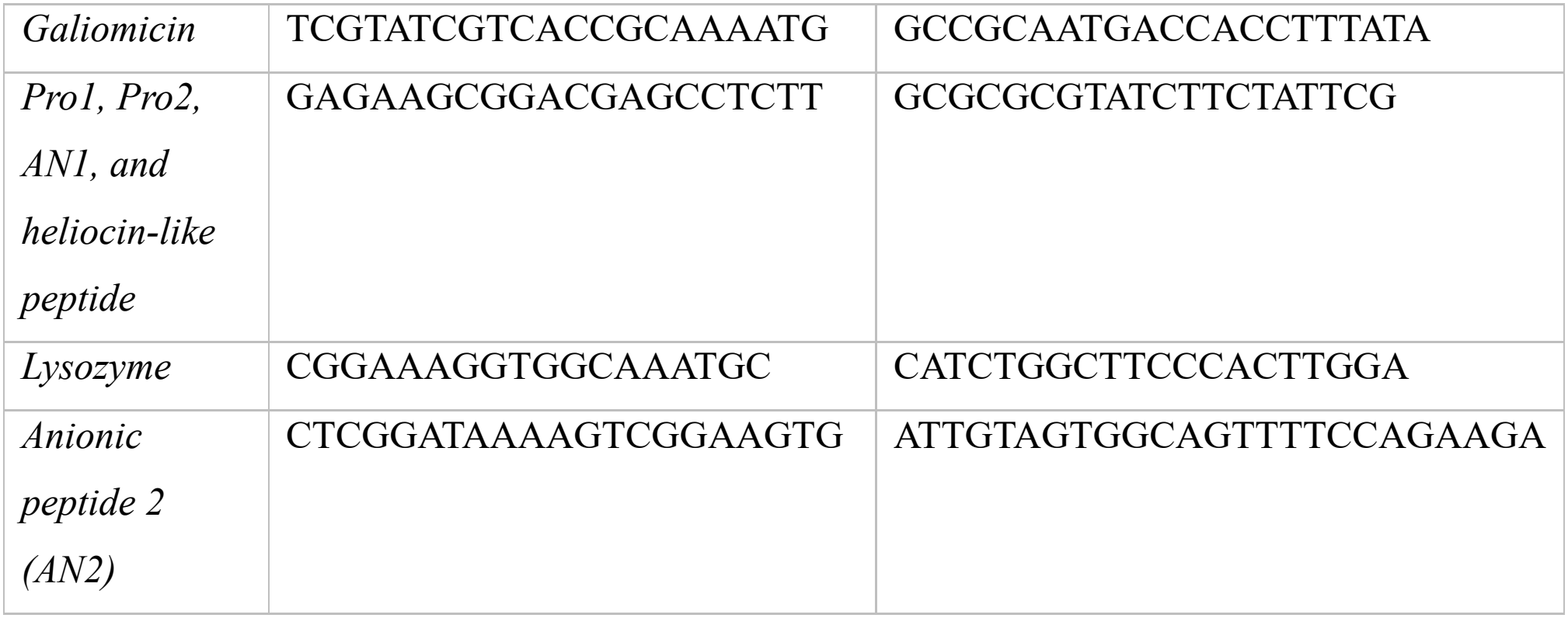
Primer sequences used for RT-qPCR analysis.

Each cDNA sample was analysed in two technical replicates. The mean of the technical replicates was used to obtain one expression value for each biological experiment. The entire experiment was performed twice independently, using separately prepared biological material.

Normalized gene-expression values were analysed separately for the 5 h and 8 h time points. For each gene and experiment, fold change was calculated by dividing the expression value measured after GOS Fb or GOS Ls treatment by the expression value in the corresponding time-matched glucose control. Fold-change values were log₂-transformed separately for each independent experiment. For graphical presentation, the mean log₂ fold change across the two experiments was shown in each heatmap cell, together with the minimum-maximum range of the two experimental values. A log₂ fold change of 0 indicates no difference relative to the corresponding glucose control, whereas positive and negative values indicate increased and decreased expression, respectively.

### 2.10. Survival assay following GOS Fb administration and *C. albicans* challenge

Final-instar *G. mellonella* larvae were randomly assigned to experimental groups containing 10 larvae each. Before injection, the larvae were immobilised by incubation on ice. The experimental group was injected into the haemocoel through one of the last pair of abdominal prolegs with 3 µL of a GOS Fb solution corresponding to a dose of 50 µg per larva. Control larvae received 10 µg of glucose in the same injection volume. At 24 h after immunisation, larvae from both groups were challenged with *C. albicans* ATCC 10231. The fungal suspension (3 µL) prepared in phosphate buffer saline (PBS, 137 mM NaCl, 2.7 mM KCl, 8.1 mM Na_2_HPO_4_, 1.5 mM KH_2_PO_4_, pH 7.4) was injected into the haemocoel through the contralateral abdominal proleg (7.5 × 10^5^ yeast cells per larva). After infection, the larvae were maintained at 37°C in darkness. Survival was monitored at regular intervals for 96 h after immunisation with *C. albicans*. Larvae that did not respond to gentle mechanical stimulation were considered dead. Representative photographs of larvae from the glucose-*C. albicans* and GOS Fb-*C. albicans* groups were taken at 24 h and 48 h after injection of *C. albicans*. The experiment was performed twice independently. Survival probability was estimated using the Kaplan-Meier method. Survival distributions in the glucose-*C. albicans* and GOS Fb-*C. albicans* groups were compared using the two-sided log-rank test. Differences were considered statistically significant at *p* < 0.05. Statistical analyses were performed using TIBCO Statistica, version 13.3.

### 2.11. Evaluation of GOSs activity against *C. albicans in vitro*

The direct effect of GOS on the proliferation of *C. albicans* was assessed using a colony-counting assay. Each reaction mixture had a final volume of 80 µL and contained 74 µL of YPD medium (0.1% yeast extract, 0.2% peptone and 0.2% glucose), 3 µL of a *C. albicans* suspension containing 2.5 × 10^5^ cells, and 3 µL of the tested solution containing glucose (10 µg), GOS Fb (50 µg) or GOS Ls (50 µg) or 3 µL of YPD medium for the control. The mixtures were incubated for 24 h at 37°C with shaking. After incubation, 920 µL of sterile 20 mM PBS (20 mM phosphate buffer, pH 7.4, containing 0.9% NaCl) was added to each sample. Subsequently, 100 µL of the resulting suspension was transferred to 900 µL of PBS, and this ten-fold dilution step was repeated once. A 40 µL aliquot of the final dilution was spread onto solid YPD medium. Following incubation of the plates for 24 h at 37°C, the colonies were counted and the viable-cell concentration was expressed as CFU/mL of the original incubation mixture. The experiment was performed on three independent occasions.

## 3. Results

### 3.1. The effect of GOSs administration on phenoloxidase activity in *G. mellonella* haemolymph

The effect of GOSs on PO activity depended on the dose, GOS source, and time after injection (Fig. 1). Following administration of 5 µg, GOS An induced only a transient increase in PO activity relative to the corresponding glucose control (Fig. 1A). The response to GOS Fb was biphasic: an initial decrease in activity (approximately 6-fold) was followed by a pronounced increase, particularly at 2 h (2-fold increase), with elevated activity (1.5- to 2-fold) also observed at later time points. Injection of GOS Ls caused the strongest increase of PO activity. Following a transient 3-fold reduction at 0.25 h, PO activity increased significantly and remained elevated from 0.5 h (4-fold) to 8 h (2-fold). The activity was also elevated at 48 h but was lower than that in the glucose control at 72 h.

**Figure 1.**
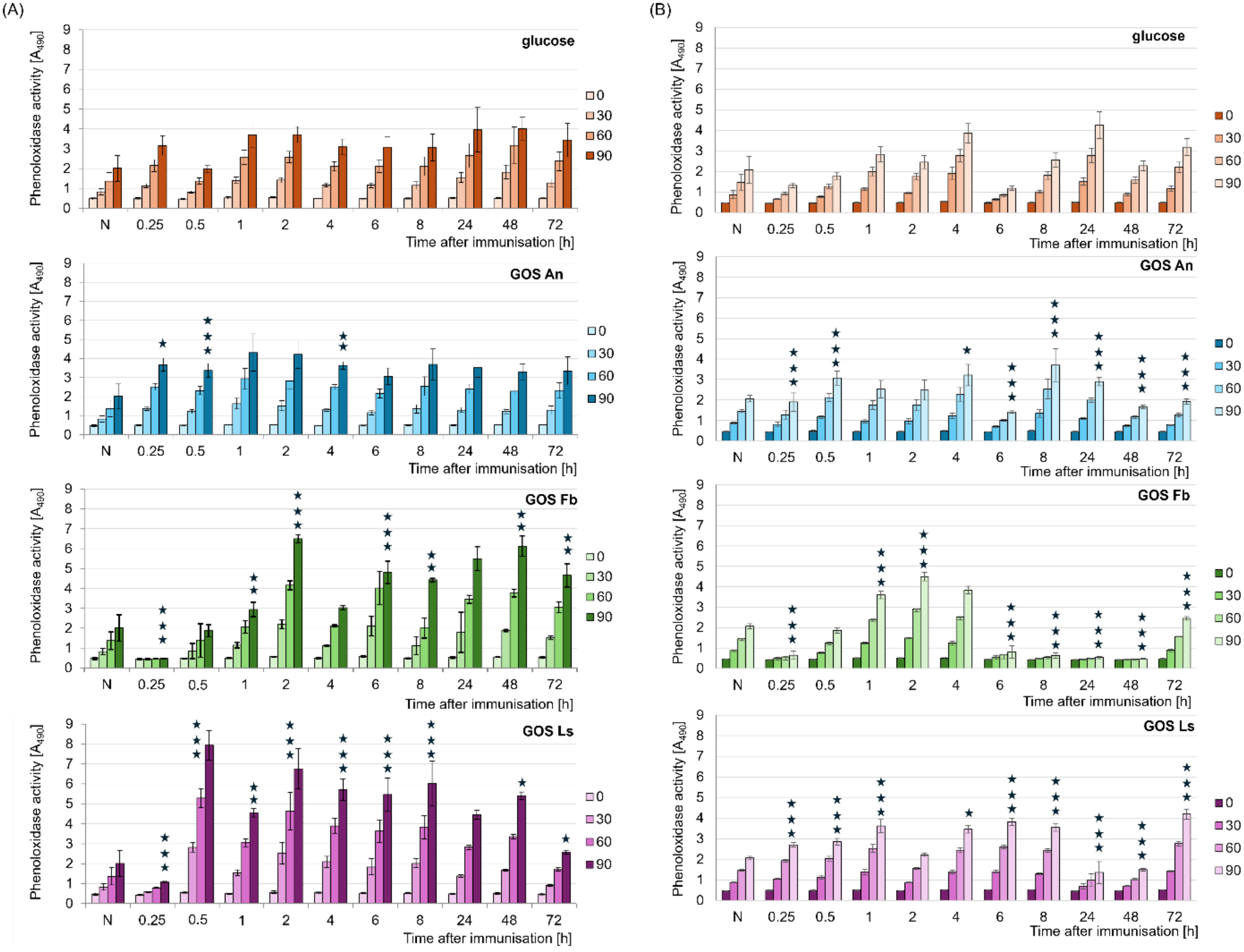
Phenoloxidase activity in the haemolymph of *G. mellonella* larvae following administration of fungal GOSs. Larvae were injected with 5 µg (A) or 50 µg (B) of GOSs derived from α-1,3-glucans of *A. niger* (GOS An), *F. betulina* (GOS Fb) or *L. sulphureus* (GOS Ls). Control larvae received the corresponding dose of glucose. Haemolymph was collected at the indicated time points after immunisation, and phenoloxidase activity was determined using DOPA as a substrate. Absorbance at 490 nm was recorded after 0, 30, 60 and 90 min of haemolymph incubation with the substrate. Values represent the mean ± SD from three independent experiments. N, non-immunised larvae. Asterisks indicate statistically significant differences between GOS-treated larvae and the respective time-matched glucose controls, determined using the values recorded after 90 min of incubation with the substrate: \**p* < 0.05, \*\**p* ≤ 0.01 and \*\*\**p* ≤ 0.001.

At the 50 µg dose, all GOS preparations induced biphasic changes in PO activity (Fig. 1B). GOS An increased PO activity at the early time points and at 6-8 h up to 1.5-fold, whereas activity was significantly lower than that in the glucose control at 24-72 h. GOS Fb induced a transient 1.75-fold decrease at 0.25 h after treatment, then increase up to 1.7-fold at 1-2 h, followed by a pronounced and sustained reduction in activity from 6 to 72 h (decrease by 3.7-, 6.8-, 4.4-fold, respectively, at 8 h, 24 h, 48 h after treatment). GOS Ls increased PO activity during the early phase of the response up to 2-fold and at 6-8 h (4.5- and 1.4-fold), reduced it at 24-48 h (3- and 1.6-fold), and induced a subsequent 1.3-fold increase at 72 h. Overall, the lower GOS dose generally enhanced PO activity, particularly following GOS Fb and GOS Ls administration, whereas the higher dose was associated with suppression at later time points, most notably for GOS Fb.

### 3.2. The effect of GOSs administration on lysozyme enzymatic activity in *G. mellonella* haemolymph

Following the injection of 5 µg GOSs, transient changes in lysozyme activity were observed (Fig. 2A). At 2 h after injection, activity was significantly increased in the GOS Fb (1.6-fold) and GOS Ls (1.8-fold) groups, whereas at 6 h, significant increases were observed in the GOS An (1.3-fold) and GOS Ls (1.8-fold) groups. The highest value was recorded at 48 h in the GOS Fb group and corresponded to an EWL-equivalent activity of 607 µg/mL (1.6-fold increase in comparison with glucose-treated larvae). In contrast, GOS An induced a transient decrease in lysozyme activity at 1 h (2.3-fold) and 8 h (1.3-fold) compared with the glucose control (Fig. 2A). The 50 µg GOS dose induced a later and more sustained increase in lysozyme activity (Fig. 2B). At 24 h post-injection, activity was significantly higher in the GOS Fb (3.3-fold) and GOS Ls (2.4-fold) groups, with the highest value recorded following GOS Fb administration (approximately 1,081 µg/mL EWL-equivalent activity). The elevated activity induced by GOS Fb persisted at 48 h (3.6-fold) and 72 h (5.2-fold). At 72 h, all three GOS preparations induced significantly higher activity than the glucose control which was mainly associated with considerable decrease in lysozyme activity at this time point after glucose administration (Fig. 2B).

**Figure 2.**
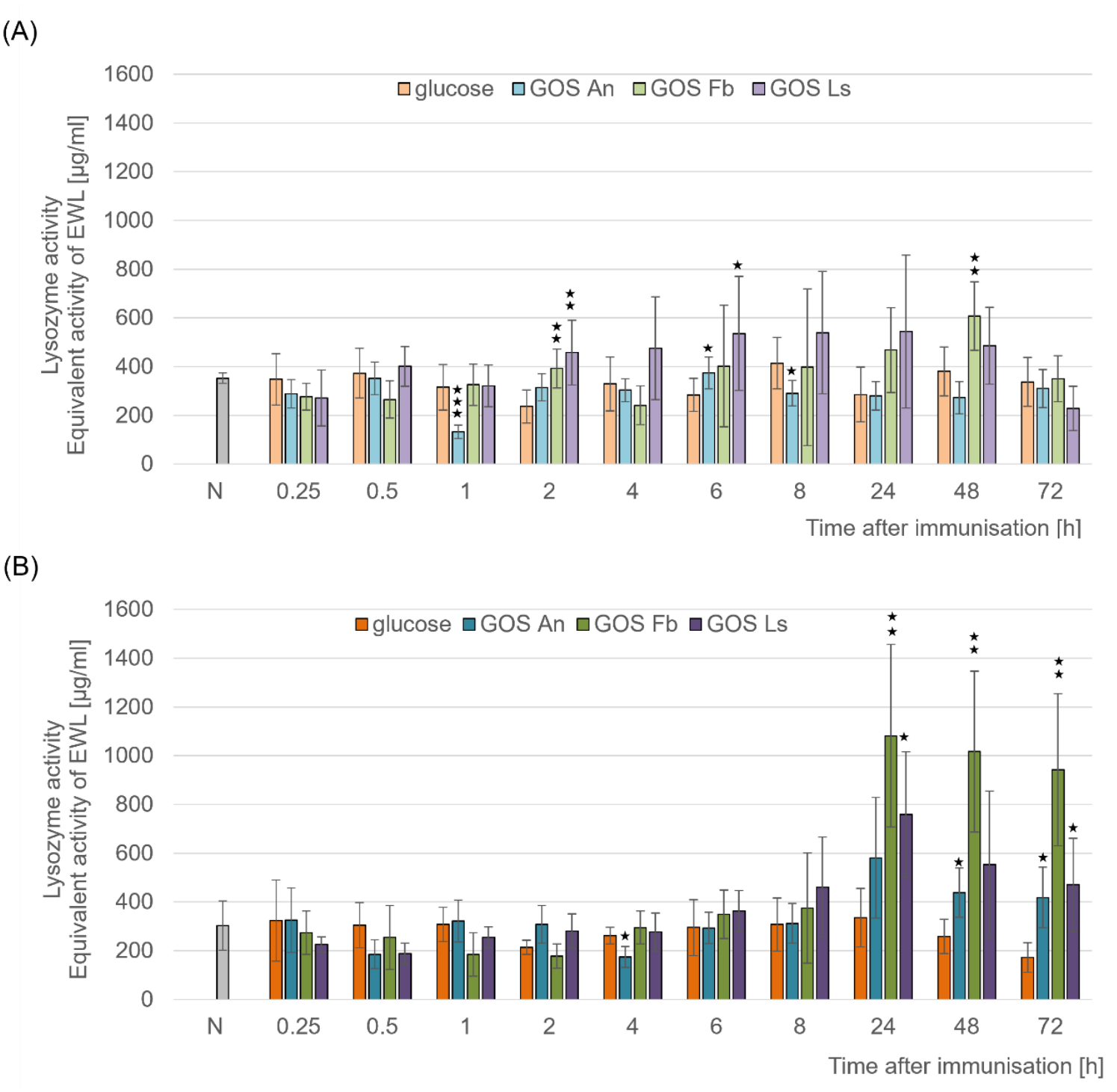
Lysozyme activity in the haemolymph of *G. mellonella* larvae following administration of fungal GOSs. Larvae were injected with 5 µg (A) or 50 µg (B) of GOSs derived from α-1,3-glucans of *A. niger* (GOS An), *F. betulina* (GOS Fb) or *L. sulphureus* (GOS Ls). Control larvae received the corresponding dose of glucose. Haemolymph was collected at the indicated time points after immunisation. Lysozyme activity was determined using a radial diffusion assay with *Micrococcus lysodeikticus* as the substrate and expressed as egg-white lysozyme-equivalent activity (EWL; µg/mL). Values represent the mean ± SD from three independent experiments. N, non-immunised larvae. Asterisks indicate statistically significant differences compared with the respective time-matched glucose control: \**p* < 0.05, \*\**p* ≤ 0.01, and \*\*\**p* ≤ 0.001.

### 3.3. The effect of GOSs administration on antibacterial activity in *G. mellonella* haemolymph

Injections of each GOS preparation induced time-, dose-, and source-dependent changes in antibacterial activity in haemolymph, expressed as cecropin B-equivalent activity (Fig. 3). In non-immunised larvae (N), the activity corresponded to activity of 1.91 µM cecropin B.

**Figure 3.**
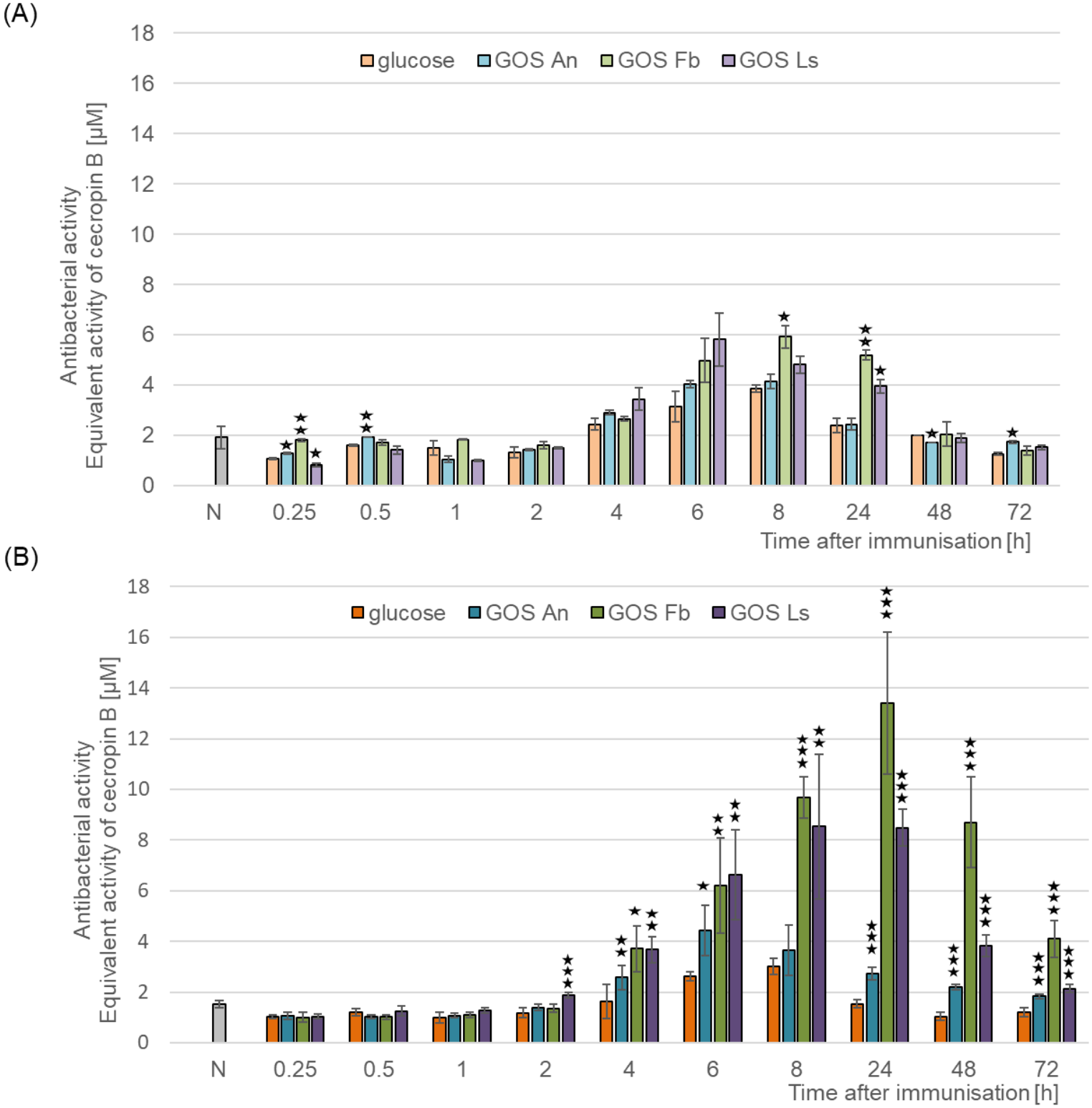
Antibacterial activity in the haemolymph of *G. mellonella* larvae following administration of fungal GOSs. Larvae were injected with 5 µg (A) or 50 µg (B) of GOSs derived from *A. niger* (GOS An), *F. betulina* (GOS Fb) or *L. sulphureus* (GOS Ls). Control larvae received the corresponding dose of glucose. Haemolymph was collected at the indicated time points after immunisation, and antibacterial activity against *Escherichia coli* was determined using an agar diffusion assay and expressed as cecropin B-equivalent activity (µM). N, non-immunised larvae. Bars represent the mean ± SD from three independent experiments. Asterisks indicate statistically significant differences compared with the time-matched glucose control: \**p* < 0.05; \*\**p* ≤ 0.01, and \*\*\**p* ≤ 0.001.

Administration of 5 µg GOSs resulted with relatively low antibacterial activity during the first 2 h (Fig. 3A). From 4 h onwards, an increase in mean activity was observed in all groups, with maximum values recorded between 6 h and 8 h. In larvae injected with GOS An, the highest mean activity (4.16 µM), was observed 8 h after injection, however this activity was similar to activity in haemolymph of glucose control group. Following administration of GOS Fb, activity also peaked at 8 h, reaching 5.92 µM cecropin B-equivalent activity, which was 1.5-fold higher than that in the glucose control. At 24 h, activity in the GOS Fb and GOS Ls groups remained significantly higher than in the glucose control, by 2.2- and 1.7-fold, respectively.

Following administration of 50 µg GOSs, the mean values of antibacterial activity were much higher, and the increased activity persisted longer than in the glucose-injected control larvae (Fig. 3B). The first significant difference was observed after 2 h, when activity in the GOS Ls group was 1.5-fold higher than that in the glucose control. At 4 and 6 h, all three GOS preparations induced a significant increase in activity relative to the control. At 6 h, the mean cecropin B-equivalent activities were 4.42 µM for GOS An (1.8-fold), 6.2 µM for GOS Fb (2.5-fold), and 6.63 µM for GOS Ls (2.6-fold). At 8 h, in the GOS Fb and GOS Ls groups activity remained significantly elevated in comparison with glucose control, reaching approximately 9.69 µM (3.2-fold) and 8.53 µM (2.8-fold) cecropin B-equivalent activity, respectively. At 24 h, all GOS preparations induced significantly higher activity than glucose. Throughout the experiment, the highest value, corresponding to 13.4 µM cecropin B-equivalent activity, was recorded at this time point after administration of GOS Fb. This value was 8.7-fold higher than that recorded after glucose injection. Relatively high antibacterial activity, equivalent to 8.6 µM cecropin B was also noted at 48 h after GOS Fb injection (Fig. 3B).

### 3.4. The effect of GOSs administration on antifungal activity in *G. mellonella* haemolymph

Antifungal activity in the haemolymph of *G. mellonella* larvae, expressed as amphotericin B-equivalent activity (AmB), was detected exclusively following administration of GOS Fb and GOS Ls (Fig. 4). No measurable antifungal activity was detected in the haemolymph of non-immunised larvae (N), in the glucose control, or following administration of GOS An at any of the analysed time points. No antifungal activity was detected in the GOS Fb or GOS Ls groups during the first 8 h after immunisation.

**Figure 4.**
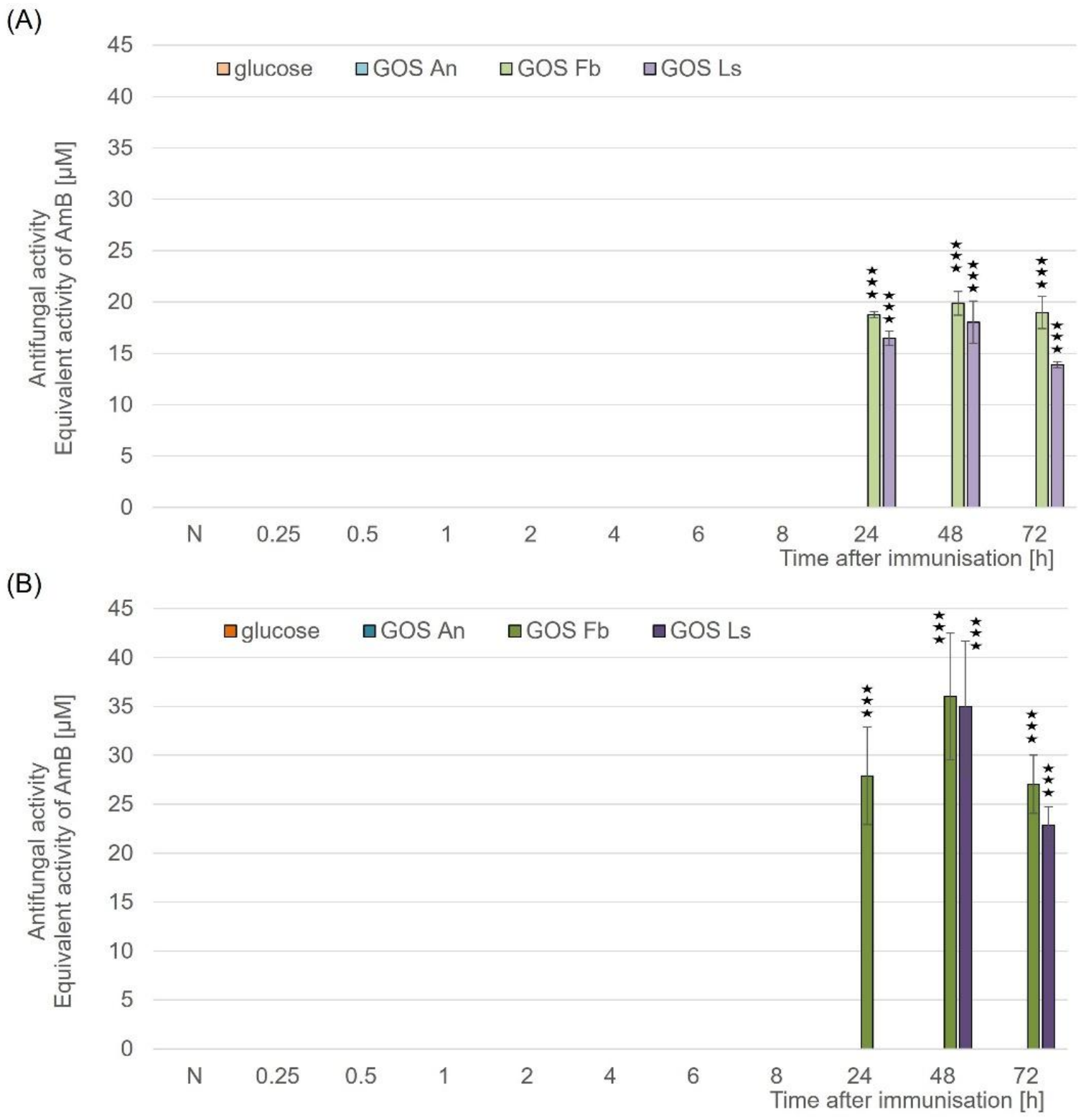
Antifungal activity in the haemolymph of *G. mellonella* larvae following administration of fungal GOSs. Larvae were injected with 5 µg (A) or 50 µg (B) of GOSs derived from α-1,3-glucans of *A. niger* (GOS An), *F. betulina* (GOS Fb) or *L. sulphureus* (GOS Ls). Control larvae received the corresponding dose of glucose. Haemolymph was collected at the indicated time points after immunisation, and antifungal activity against *A. niger* was determined using an agar diffusion assay and expressed as amphotericin B-equivalent activity (AmB; µM). Values represent the mean ± SD from three independent experiments. N, non-immunised larvae. The absence of a bar indicates that no antifungal activity was detected. All non-zero values marked with asterisks were significantly higher than those in the corresponding glucose control. Asterisks indicate statistically significant differences compared with the respective time-matched glucose control: \*\*\**p* ≤ 0.001.

Following administration of 5 µg GOS, antifungal activity first became detectable after 24 h. In the GOS Fb group, the mean activity was 18.77 µM AmB-equivalent activity at 24 h, reached its highest value at 48 h (19.87 µM), and remained at a similar level at 72 h (18.97 µM). Following administration of GOS Ls, activity was 16.48 µM at 24 h, increased to 18.03 µM at 48 h, and subsequently decreased to 13.88 µM at 72 h (Fig. 4A).

Following administration of 50 µg GOS Fb, antifungal activity was 27.91 µM AmB-equivalent activity at 24 h and reached a maximum of 36.02 µM at 48 h, before decreasing to 27.04 µM at 72 h. In the group receiving 50 µg GOS Ls, no activity was detected at 24 h. Activity appeared at 48 h, reaching 35 µM, and subsequently decreased to 22.87 µM at 72 h (Fig. 4B).

### 3.5. Changes in the polypeptide profile of *G. mellonella* haemolymph following GOS injection

Tris-tricine SDS-PAGE analysis of *G. mellonella* haemolymph methanolic extracts revealed that the main detectable changes in the peptide profiles concerned GOS Fb and GOS Ls groups and involved additional peptide bands with apparent molecular masses below 6.5 kDa. No such bands were observed in haemolymph from non-immunised larvae, glucose-injected controls, or larvae injected with GOS An (Fig. 5).

**Figure 5.**
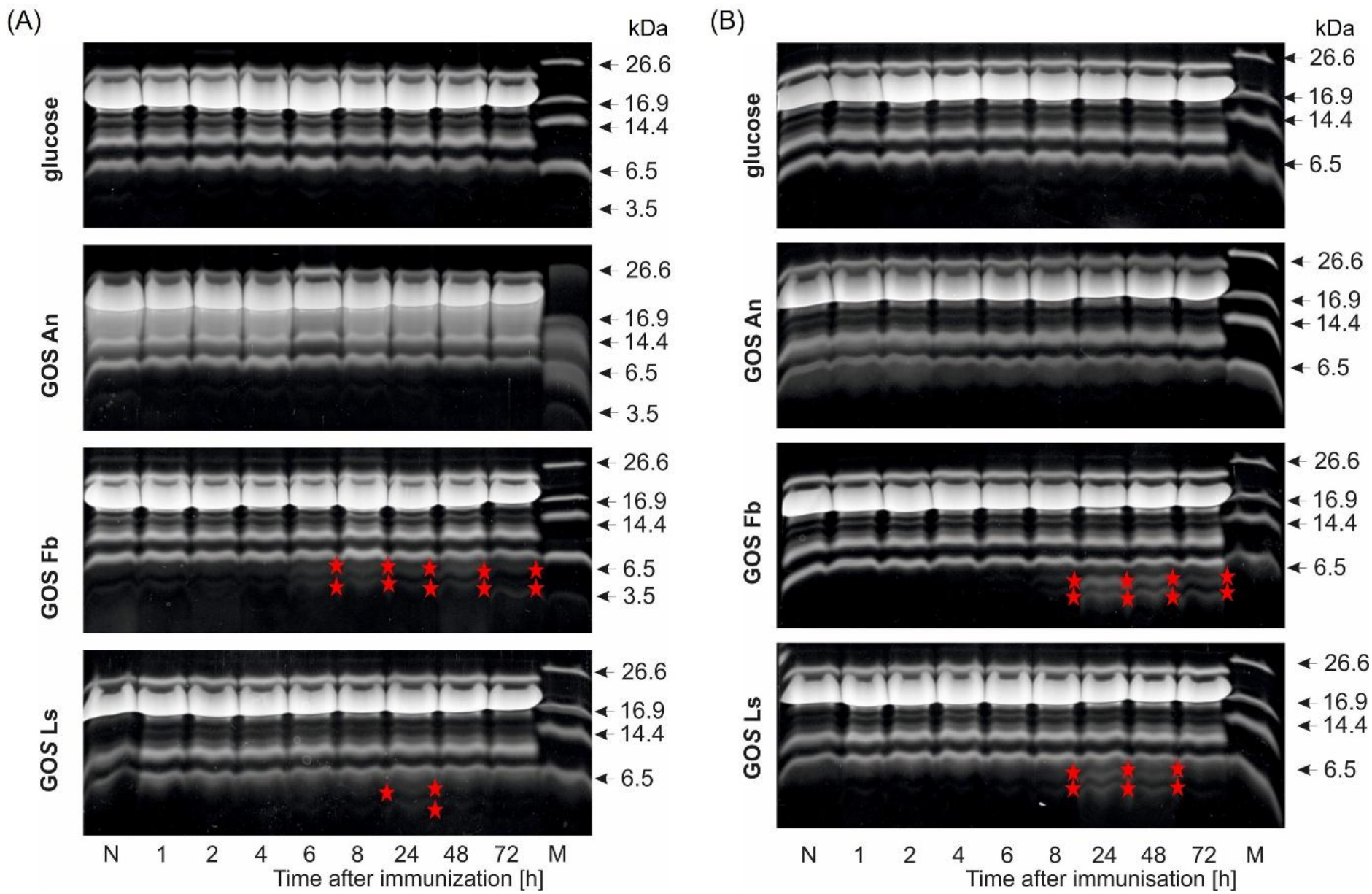
Low-molecular-mass protein and peptide profiles of haemolymph methanolic extracts from *G. mellonella* larvae following administration of fungal GOSs. Larvae were injected with 5 µg (A) or 50 µg (B) of GOSs derived from α-1,3-glucans of *A. niger* (GOS An), *F. betulina* (GOS Fb) or *L. sulphureus* (GOS Ls). Control larvae received the corresponding dose of glucose. Haemolymph was collected at the indicated time points after immunisation, and the methanolic extracts were separated by Tris-tricine SDS-PAGE and stained with Coomassie. Red asterisks indicate additional low-molecular-mass protein or peptide bands appearing after GOS administration. N, non-immunised larvae; M, molecular-mass markers. Marker sizes are given in kDa.

Following the injection of 5 µg GOS Fb, two faint additional bands below 6.5 kDa appeared at 6 h, remained equally faintly detectable at 8h and 24 h, while at 48 h, they were more clearly visible (Fig. 5A). In larvae receiving 5 µg GOS Ls, a single additional peptide band was visualized at 8 h, while at 24 h two peptide bands were detected. Following the administration of 50 µg GOS Fb, two additional peptide bands below 6.5 kDa were faintly visible at 8 h, while they were clearly detectable at 24 h, 48 h, and 72 h (Fig. 5B). After treatment with 50 µg GOS Ls, two similar bands were detected at 8 h (faintly visible), 24 h and 48 h but they were no longer clearly detectable at 72 h. Thus, the most persistent changes in the low-molecular-mass haemolymph components were observed after GOS Fb administration, whereas the response to GOS Ls was weaker and transient. In both cases, administration of a higher dose of GOS resulted in a stronger response, as reflected by a more pronounced pattern of additional peptide bands below 6.5 kDa (Fig. 5B).

### 3.6. Changes in the levels of antimicrobial peptides in haemolymph of GOS-challenged *G. mellonella* larvae

RP-HPLC separation of the methanolic extracts of haemolymph collected 24 h after injection revealed considerable differences in protein/peptide levels between GOS Fb and GOS Ls groups in comparison with non-injected larvae as well as glucose-injected controls. Figure 6 shows representative chromatograms illustrating the differences in levels between individual protein/peptide fractions, while Figure 7 presents the fold-increase in the levels of selected protein/peptide fractions, specifically those that showed at least a two-fold increase in comparison with glucose control (see also Supplementary material Figure S2 and Table S2). Based on results from N-terminal sequencing, fractions 25, 32, 33, 35, 38, 40, and 41 were identified as *G. mellonella* proline-rich peptide 1 (Pro1), anionic peptide 1 (AN1), a defensin-like peptide, lysozyme, galiomicin, proline-rich peptide 2 (Pro2), and apolipophoricin, respectively. Significant increases were detected for six of the seven mentioned compounds, i.e., Pro2, Pro1, AN1, a defensin-like peptide, galiomicin, and lysozyme. These differences were statistically significant for both GOS Fb and GOS Ls (Fig. 8).

**Figure 6.**
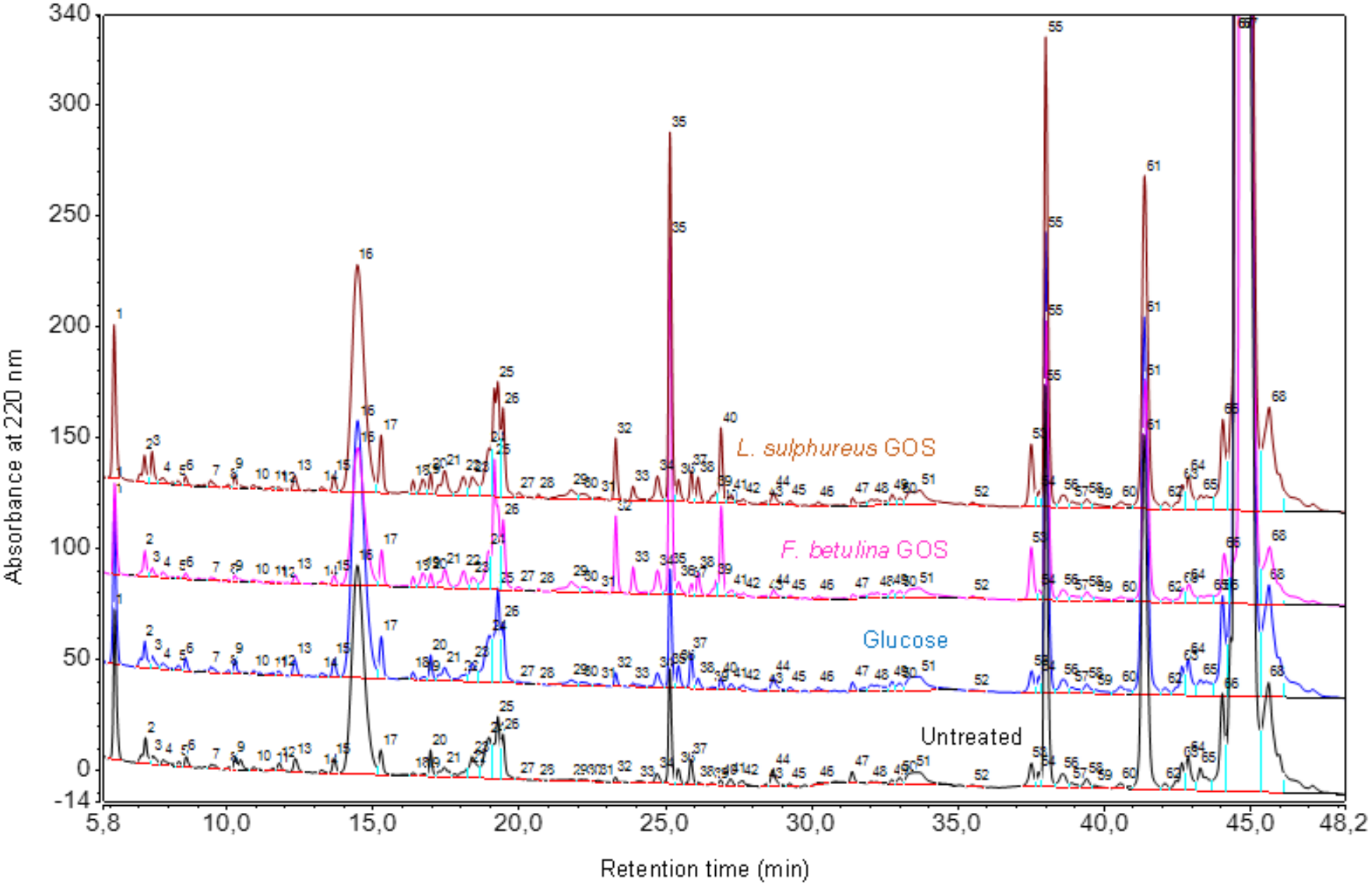
Representative HPLC chromatograms showing the separation of peptides and proteins from haemolymph extracts of *G. mellonella* larvae treated with different fungal GOSs. Black chromatogram: untreated larvae (control), blue: larvae injected with glucose, magenta: larvae injected with *F. betulina* GOSs, and brown: larvae injected with *L. sulphureus* GOSs. The areas under the consecutively numbered peaks were used to determine the relative levels of particular compounds in each haemolymph.

**Figure 7.**
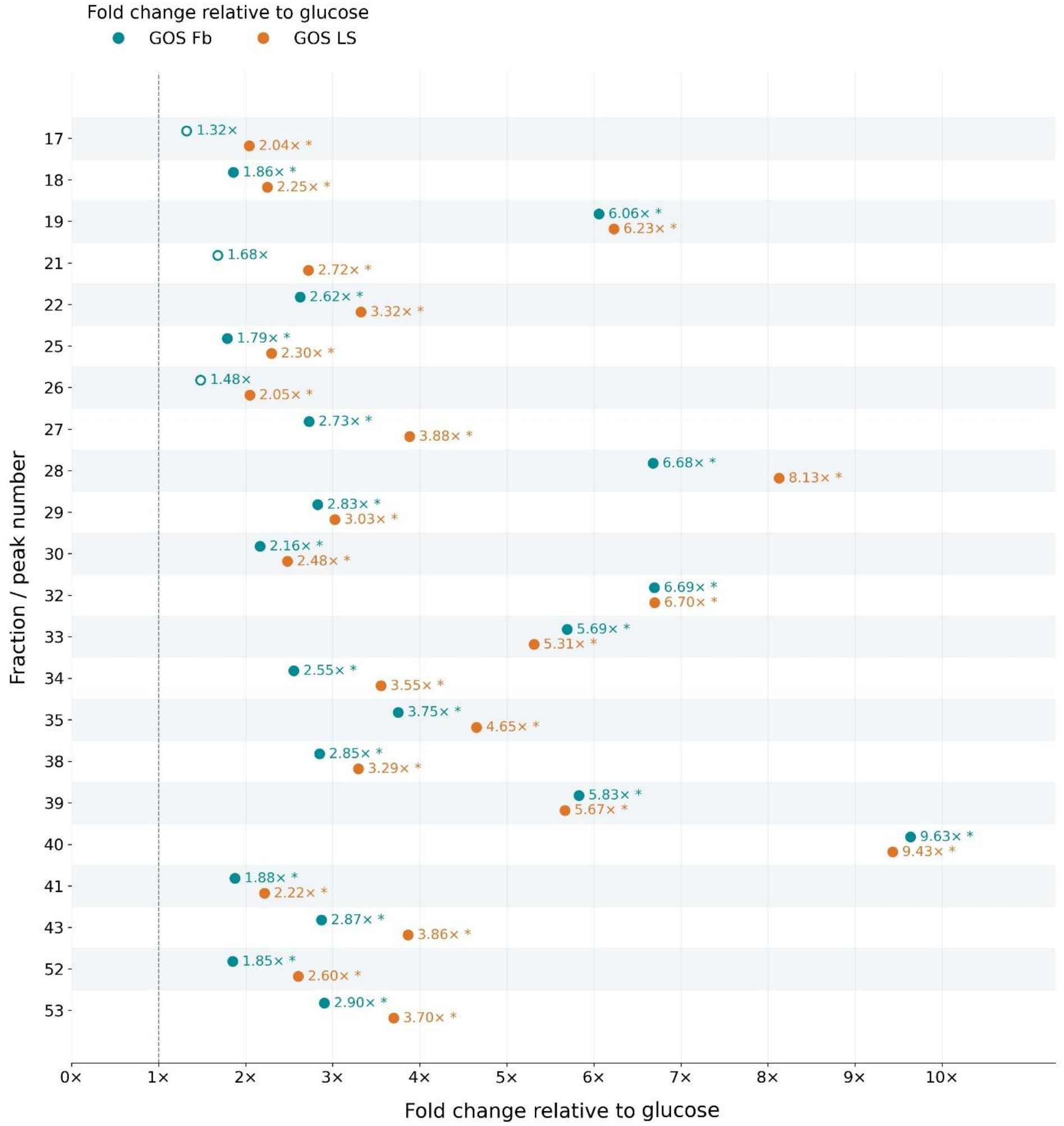
Changes in the relative abundance of selected haemolymph chromatographic fractions following GOS administration. Fold changes were calculated from the mean peak areas measured after GOS Fb or GOS Ls administration relative to the corresponding mean for the glucose control. Statistical analyses were performed on untransformed peak-area values obtained from three independent experiments per group using one-way ANOVA followed by a two-sided Dunnett’s test. Filled markers and asterisks indicate significant differences from the glucose control (*Dunnett-adjusted p* < 0.05). Open markers indicate non-significant comparisons. Among the chromatographic fractions shown in Figure 6, fractions 25, 32, 33, 35, 38, 40 and 41 were identified as proline-rich peptide 1 (Pro1), anionic peptide 1 (AN1), a defensin-like peptide, lysozyme, galiomicin, proline-rich peptide 2 (Pro2), apolipophoricin, respectively.

**Figure 8.**
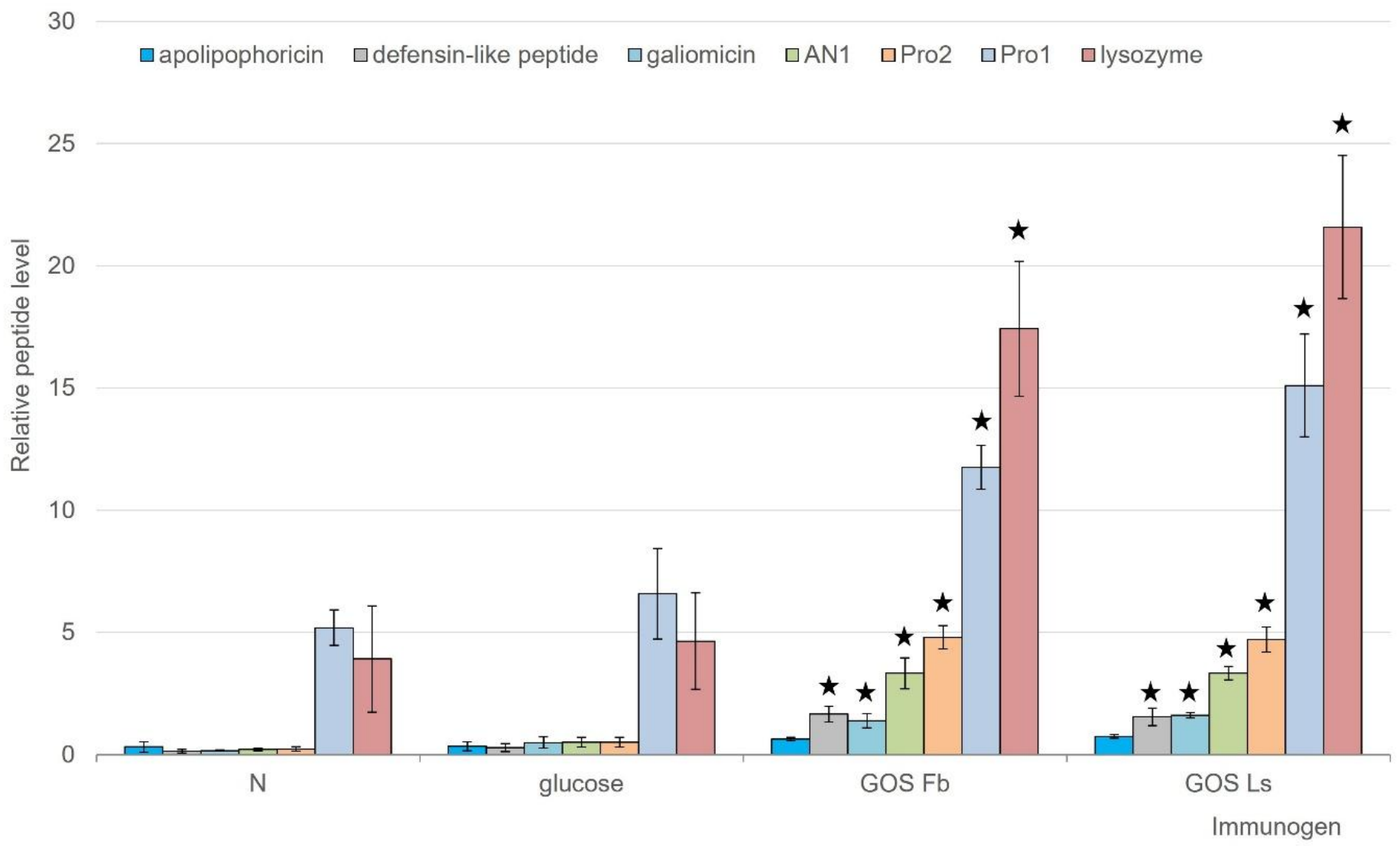
Relative levels of selected antimicrobial peptides in the haemolymph of *G. mellonella* larvae following administration of fungal GOSs. Larvae were injected with glucose (control) or 50 µg of glucooligosaccharides derived from α-1,3-glucans of *F. betulina* (GOS Fb) or *L. sulphureus* (GOS Ls), and haemolymph was collected 24 h after treatment. The relative peptide levels were determined following HPLC separation and peptide identification as described in the Materials and Methods. Values represent the mean ± SD from three independent experiments. Asterisks indicate statistically significant differences at *p* < 0.05. N, non-immunised larvae; AN1, anionic peptide 1; Pro1 and Pro2, proline-rich peptides 1 and 2.

The most pronounced increase was observed for Pro2, whose relative level increased from 0.50 ± 0.20 in the glucose control to 4.80 ± 0.48 (9.6-fold) after GOS Fb administration and 4.70 ± 0.51 (9.4-fold) after GOS Ls administration. Both preparations also strongly increased the level of AN1, from 0.50 ± 0.20 in the glucose control to approximately 3.33 (6.66-fold) in both GOS-treated groups. The levels of the defensin-like peptide and galiomicin were also significantly elevated after administration of either GOS preparation. The defensin-like peptide level increased from 0.29 ± 0.17 in the glucose control to 1.65 ± 0.32 (5.7-fold) after GOS Fb treatment and 1.54 ± 0.37 (5.3-fold) after GOS Ls treatment. Galiomicin level increased from 0.49 ± 0.23 to 1.39 ± 0.29 (2.8-fold) and 1.61 ± 0.10 (3.3-fold), respectively. The Pro1 level reached 11.76 ± 0.90 (1.79-fold) in the GOS Fb group and 15.10 ± 2.10 (2.3-fold) in the GOS Ls group, compared with 6.58 ± 1.85 in the glucose control. The relative lysozyme level increased from 4.64 ± 1.97 in the glucose control to 17.42 ± 2.76 (3.75-fold) and 21.58 ± 2.92 (4.65-fold) in the GOS Fb and GOS Ls groups, respectively. Although the mean apolipophoricin level increased from 0.34 ± 0.19 in the glucose control to 0.63 ± 0.08 after GOS Fb injection and 0.75 ± 0.07 after GOS Ls injection, these differences were not statistically significant. Overall, GOS Fb and GOS Ls produced similar patterns of peptide increase in *G. mellonella* haemolymph, whereas GOS Ls was associated with higher mean levels of Pro1 and lysozyme (Fig. 8).

In addition to identified *G. mellonella* AMPs, considerable increase was also noticed for other fractions, e.g., fractions 19, 28, and 39, were protein/peptide levels in both GOS-challenged groups increased approximately 6-, 6.5-8-, and 5.5-6-fold, respectively, in comparison with glucose injected controls (Fig. 7, Supplementary material Table S2). Further research is needed for identification of these haemolymph components.

### 3.7. Changes in the expression of antimicrobial peptide genes in fat body of GOS-challenged *G. mellonella* larvae

The effects of GOSs on the expression of genes encoding AMPs were evaluated relative to the corresponding time-matched glucose-injected controls. Both GOS Fb and GOS Ls increased the expression of most of the analysed genes in larval fat body at 5 h and 8 h after injection (Fig. 9). The strongest response was observed for the gene encoding gallerimycin. Following GOS Fb administration, the mean log₂FC values were 3.98 at 5 h and 4.08 at 8 h, corresponding to approximately 16- and 17-fold higher expression, respectively, than in the corresponding glucose controls. GOS Ls also increased *gallerimycin* expression, although the response was weaker and decreased from a mean log₂FC of 2.78 at 5 h to 2.31 at 8 h. *Cecropin* gene expression was consistently elevated following challenge with both GOS preparations at both sampling times.

**Figure 9.**
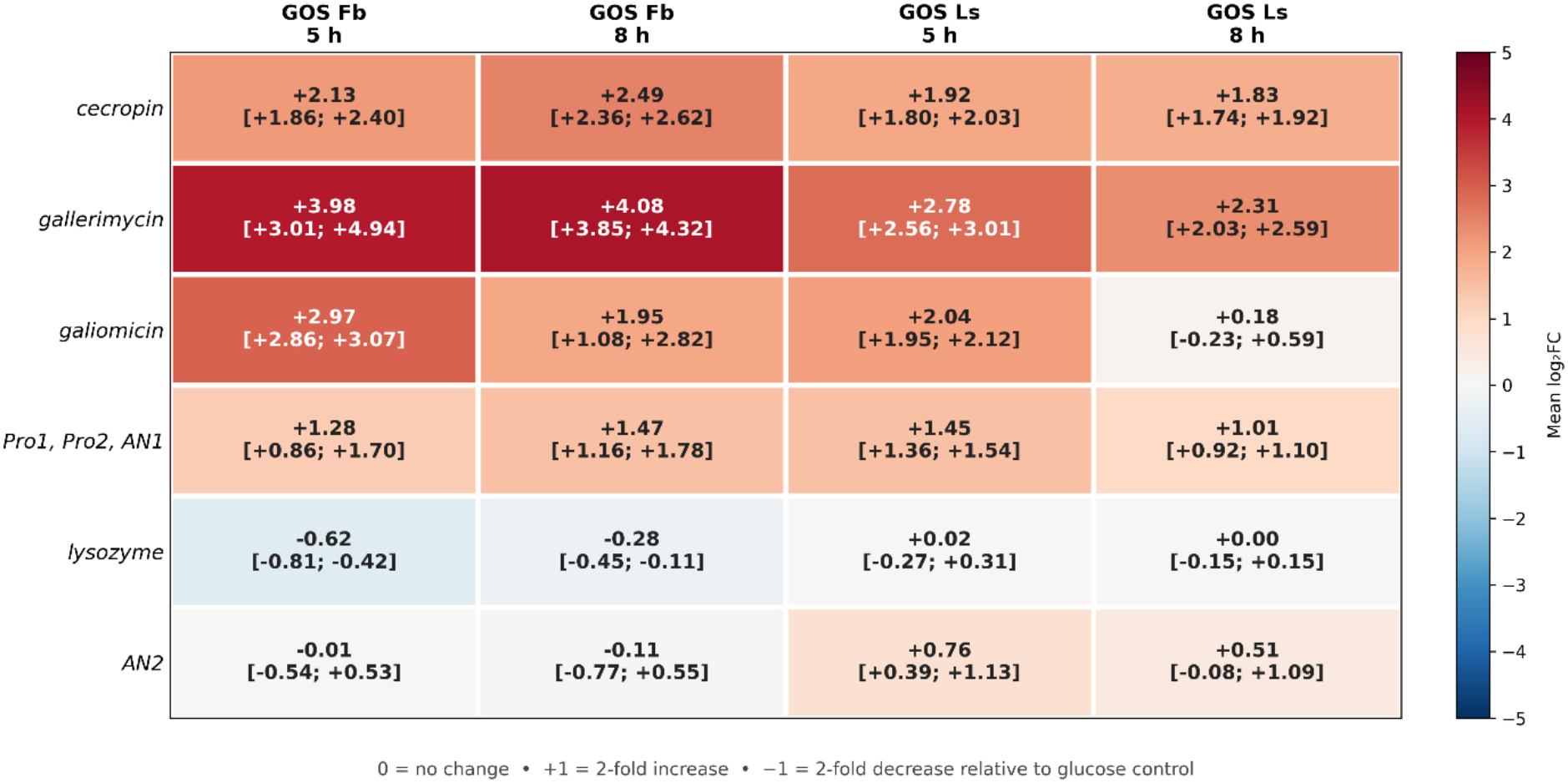
Relative expression of antimicrobial peptide-encoding genes in the fat body of *G. mellonella* larvae following GOS administration. Larvae were injected with 50 µg of GOSs derived from α-1,3-glucans of *F. betulina* (GOS Fb) or *L. sulphureus* (GOS Ls), and fat bodies were collected 5 h and 8 h after injection. Gene expression was analysed by RT-qPCR, normalised to the reference gene *S7e* and expressed as log₂ fold change (log₂FC) relative to the respective time-matched glucose control. The Pro1/Pro2/AN1 row represents the collective transcript signal assigned to *Pro1*, *Pro2* and *AN1*. Values in the cells represent the mean log₂FC from two independent biological experiments, whereas values in brackets indicate the range between the experiments (n=2). Red and blue indicate increased and decreased expression, respectively, while white denotes no change (log₂FC = 0).

Mean log₂FC values ranged from 1.83 to 2.49, corresponding to an approximately 3.6- to 5.6-fold increase relative to the glucose controls. GOS Fb induced a slightly stronger response at 8 h, whereas the response to GOS Ls was weaker at this sampling time. A pronounced increase in *galiomicin* expression was observed at 5 h following the administration of both GOS Fb and GOS Ls, with mean log₂FC values of 2.97 and 2.04, respectively. At 8 h, the response to GOS Fb persisted, although its magnitude differed between the two experiments. In contrast, following GOS Ls administration, *galiomicin* expression at 8 h was close to the glucose-control level (mean log₂FC = 0.18), and the two experiments did not show a consistent direction of change. For AN2, a reproducible increase in expression was observed only at 5 h following GOS Ls administration (mean log₂FC = 0.76). In the remaining experimental variants, the changes were small and their direction was not consistent between the two experiments. The transcript signal assigned collectively to *Pro1, Pro2* and *AN1* was consistently elevated following the administration of both GOS preparations. Mean log₂FC values ranged from 1.01 to 1.47, corresponding to an approximately 2.0- to 2.8-fold increase relative to the glucose controls. A different response was observed for the *lysozyme* gene. GOS Fb reduced its expression at both 5 h (mean log₂FC = -0.62) and 8 h (mean log₂FC = -0.28), whereas following GOS Ls administration, *lysozyme* expression remained close to the glucose-control level.

Overall, GOS Fb induced a stronger and more sustained increase in the expression of genes encoding gallerimycin, cecropin and galiomicin, whereas the response to GOS Ls was strongest at 5 h and generally weakened by 8 h.

### 3.8. GOS Fb administration increases the survival of *G. mellonella* larvae infected with *C. albicans*

Immunisation with GOS Fb significantly prolonged the survival of *G. mellonella* larvae subsequently infected with *C. albicans* (Fig. 10). In the glucose-treated control group, mortality increased rapidly from approximately 20 h after immunisation. Survival decreased to approximately 40% at 24 h, with complete mortality recorded by 60 h (Fig. 10A).

**Figure 10.**
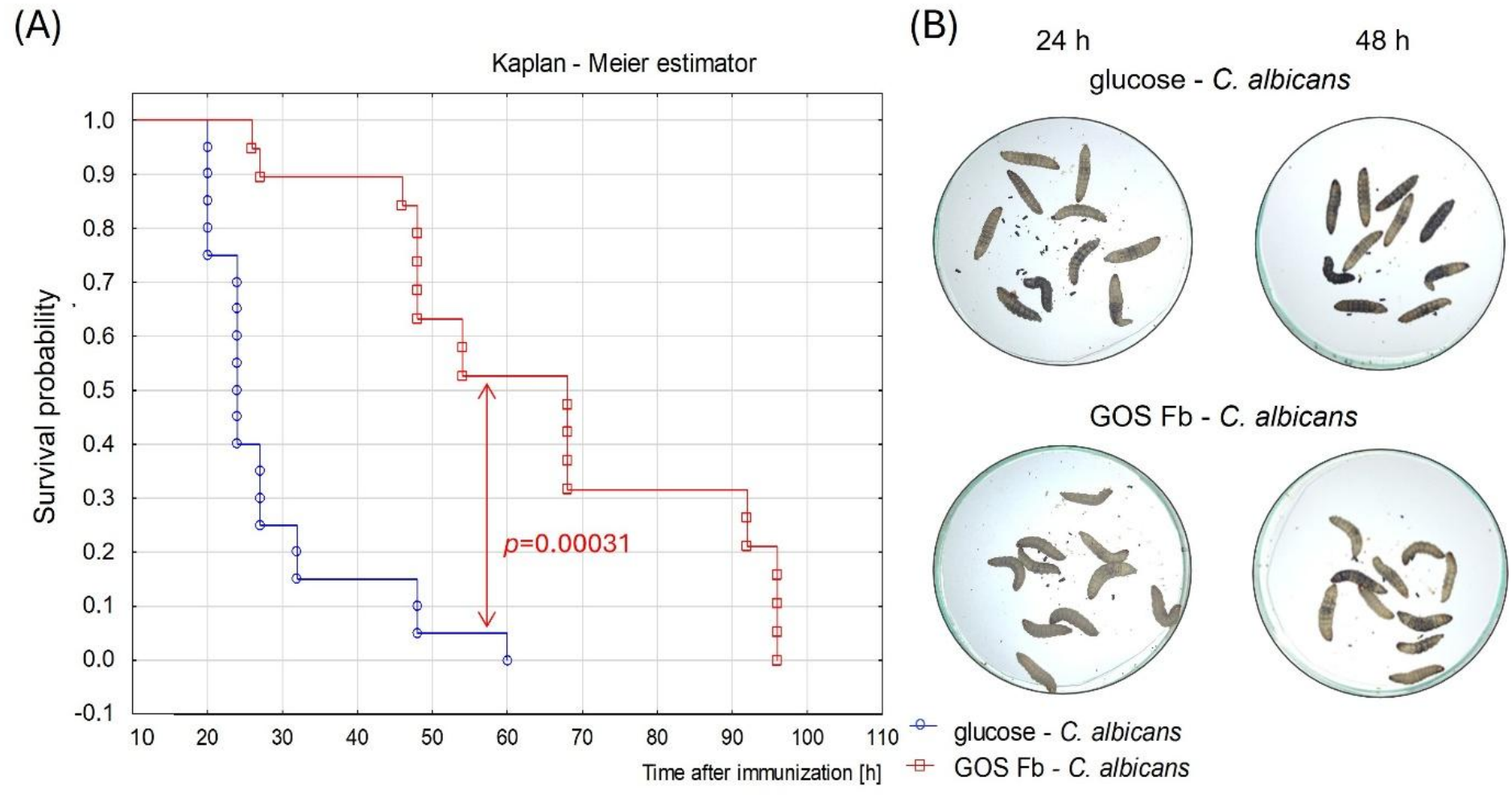
Effect of GOS Fb immunisation on the survival of *G. mellonella* larvae infected with *C. albicans*. Larvae were injected with 50 µg of GOS Fb or the corresponding dose of glucose and subsequently challenged with *C. albicans*. (A) Kaplan-Meier survival curves for the glucose-*C. albicans* and GOS Fb-*C. albicans* groups. Survival distributions were compared using the two-sided log-rank test (*p* = 0.00031; *n* = 20 larvae per group). (B) Representative images of larvae from both groups at 24 and 48 h after immunisation. GOS Fb, GOSs obtained from *F. betulina*.

In contrast, mortality in the GOS Fb-treated group was delayed. Survival remained at 100% at 24 h and was approximately 60% at 48 h. Approximately half of the GOS Fb-treated larvae remained alive from 54 h until 68 h, and complete mortality was recorded at 96 h. Kaplan-Meier analysis demonstrated a significant difference between the survival distributions of the GOS Fb-*C. albicans* and glucose-*C. albicans* groups (*p* = 0.00031). The photographic documentation was consistent with the survival data (Fig. 10B). More pronounced darkening and melanisation were visible among glucose-treated larvae, particularly at 48 h after immunisation, whereas a greater proportion of GOS Fb-treated larvae retained a lighter body colour. Overall, GOS Fb administration markedly delayed *C. albicans*-induced mortality but did not provide complete protection throughout the observation period. Furthermore, larvae that were administered GOS Fb prior to infection exhibited greater mobility than the control larvae.

To determine whether the protective effect of GOS observed in *G. mellonella* could be attributed to direct antifungal activity against the pathogen, the influence of GOS Fb and GOS Ls on *C. albicans* viability was examined *in vitro*. After 24 h of incubation, no statistically significant differences in viable-cell numbers were found among the YPD, glucose, GOS Fb and GOS Ls groups. CFU numbers following treatment with GOS Fb and GOS Ls were comparable to those in the YPD control (Supplementary Figure S3). Thus, at the tested dose of 50 µg, neither GOS preparation reduced *C. albicans* viability, indicating that the protection observed *in vivo* was not caused by a direct candidacidal effect of GOSs.

## 4. Discussion

Oligosaccharides are low molecular mass carbohydrates composed of a limited number of monosaccharide residues linked by glycosidic bonds. They occur naturally in plants, algae, fungi and bacteria, and can also be produced by partial chemical or enzymatic depolymerisation of polysaccharides or by enzyme-catalysed synthesis from low-molecular-mass sugar substrates (Liang et al., 2018; Zeng et al., 2023). Their physicochemical and biological properties are strongly influenced by monosaccharide composition, degree of polymerisation, linkage type, and branching pattern (Fuchs et al., 2018; Han et al., 2020). Consequently, structurally related oligosaccharides may differ substantially in prebiotic, antimicrobial, antioxidant, antitumour, and immunomodulatory activity (Liang et al., 2018; Czerwonka et al., 2019; Wiater et al., 2020). Their effects on immunity may be mediated indirectly through changes in the intestinal microbiota or directly through recognition by host pattern-recognition receptors and activation of intracellular signalling pathways (Fuchs et al., 2018; Zeng et al., 2023).

The present study demonstrates that fungal α-(1→3)-glucan-derived GOSs modulate several components of the humoral immune response of *G. mellonella*. The observed effects depended on the fungal source of the GOS preparation, the administered dose and the time after injection. GOS treatment affected phenoloxidase and lysozyme activities, increased the expression of several genes encoding antimicrobial peptides, and altered the low-molecular-mass polypeptide profile of the haemolymph. The findings indicate that fungal α-(1→3)-GOSs are recognised by the *G. mellonella* immune system and may act as immunomodulatory molecules. Among the analysed preparations, GOS Fb generally induced the strongest and most sustained response, whereas the effects of GOS Ls and GOS An were more variable and time-dependent.

For GOS An, the present findings should be considered in the context of our previous studies on its native α-(1→3)-glucan parent isolated from *A. niger*. This research was the first to demonstrate that α-(1→3)-glucan is recognised by the *G. mellonella* immune system and is capable of inducing an immune response, allowing this polysaccharide to be classified as a new pathogen-associated molecular pattern (PAMP); at the same time, however, the same native glucan was found to transiently inhibit activity of the proPO system (Stączek et al., 2020; 2021).

Across the three tested GOSs, PO activity in the haemolymph followed a dose-, source-, and time-dependent, biphasic pattern, combining an early, transient increase or decrease with a subsequent, more pronounced and often prolonged change in the opposite direction. In particular, this biphasic pattern was evident at the 50 µg dose, however with markedly different late-phase outcomes: PO activity after GOS An injection remained significantly lower than the glucose control from 24 to 72 h, GOS Fb induced a transient activation at 1-2 h followed by a pronounced and sustained reduction from 6 to 72 h, and GOS Ls showed an early increase, a reduction at 24-48 h, and a renewed increase at 72 h. Such biphasic kinetics have been described for other PO-activating stimuli and are thought to reflect the sequential recruitment of distinct steps of the proPO activation cascade together with the action of endogenous inhibitors of the proPO system, as well as active PO that limits the extent and duration of melanisation, since uncontrolled PO activity is costly to the host (González-Santoyo and Córdoba-Aguilar, 2012). Therefore, the sustained reduction of PO activity, most noticeable after 50 µg GOS Fb administration, should not be interpreted as general immunosuppression, particularly because AMP gene expression and antimicrobial activity increased concurrently. This inverse pattern is biologically plausible, as it was demonstrated that lysozyme, *Galleria* defensin (galiomicin), Pro1, and AN2 can inhibit PO activity in *G. mellonella* haemolymph (Zdybicka-Barabas et al., 2014). Modulation of PO activity by oligosaccharides is not restricted to glucans, to Lepidoptera, or even to insects: oral administration of chitooligosaccharides induced additional PO molecular forms and altered total PO activity in the honeybees *Apis mellifera*, houseflies *Musca domestica*, and Colorado potato beetles *Leptinotarsa decemlineata* alike (Saltykova et al., 2003), while dietary fructooligosaccharides similarly enhanced PO activity in the marine invertebrate, a sea cucumber *Apostichopus japonicus* (Zhang et al., 2010), indicating that oligosaccharide-driven regulation of the proPO system is a broadly conserved feature of invertebrate innate immunity rather than a peculiarity of the GOS-*Galleria* system.

Injection of GOSs also modulated lysozyme activity in *G. mellonella* haemolymph in a dose-, source-, and time-dependent manner. At the 5 µg dose, lysozyme activity increased only transiently, reaching a maximum 1.5-fold increase 48 h after GOS Fb injection in comparison with glucose control. The 50 µg dose produced a later and more sustained increase, significantly higher than the glucose control in the GOS Fb (3.3-fold) and GOS Ls (2.4-fold) groups from 24 h onward; by 72 h, all three GOS preparations had induced significantly higher lysozyme activity than glucose. Similar temporal changes have been reported in *G. mellonella* exposed to fungal immunogens. Native *A. niger* α-(1→3)-glucan induced the highest haemolymph lysozyme activity 24-48 h after administration (Stączek et al., 2020), closely resembling the delayed response observed here. A pronounced lysozyme response to fungi is well documented in *G. mellonella*: infection with *A. fumigatus* conidia increased lysozyme protein abundance approximately 5-fold within 6 h (Sheehan et al., 2018), a time frame comparable to the early lysozyme induction observed here after GOS Fb and GOS Ls administration. Because lysozyme and other defence peptides have been shown to act as endogenous suppressors of PO activity in *G. mellonella* haemolymph (Zdybicka-Barabas et al., 2014), the sustained increase in lysozyme activity observed after the 50 µg dose of GOS Fb from 24 h onward is temporally consistent with, and may partly account for, the concurrent, pronounced reduction of PO activity recorded in haemolymph after GOS Fb administration. Furthermore, *G. mellonella* lysozyme itself has been shown to directly kill *C. albicans* by a non-enzymatic mechanism that triggers apoptosis-like changes in the fungal cells (loss of mitochondrial membrane potential, phosphatidylserine exposure, DNA fragmentation) rather than by hydrolysing cell-wall polysaccharides (Sowa-Jasiłek et al., 2016), so the elevated lysozyme activity induced by GOS Fb and GOS Ls may itself contribute directly to the antifungal activity of the haemolymph of these larvae, in addition to its indirect, PO-modulating role.

An important parameter indicating the activation of the insect immune response is antimicrobial activity in the haemolymph. GOSs administration increased haemolymph antibacterial activity in a dose-, time-, and source-dependent manner. At 5 µg, activity peaked at 6-8 h and remained significantly elevated at 24 h after GOS Fb and GOS Ls treatment (1.5- to 2.2-fold increase). The 50 µg dose induced an earlier and more sustained response, being 3.2- and 2.8-fold higher 8 h after GOS Fb and GOS Ls administration, respectively, and 8.7-fold higher 24 h after GOS Fb injection in comparison with glucose control.

Most interestingly, antifungal activity of haemolymph showed a markedly more restricted, source-dependent profile: it was detected exclusively after administration of GOS Fb and GOS Ls, only from 24 h onward, and was never observed in non-immunised, glucose-injected or GOS An-treated larvae, irrespective of dose. The emergence of additional, low-molecular-mass (<6.5 kDa) peptide bands in the electrophoretic profiles of GOS Fb- and GOS Ls-injected larvae, but not in naive, glucose-injected or GOS An-challenged ones, was also observed. The size range is compatible with mature *G. mellonella* AMPs and AMP-derived fragments (Cytryńska et al., 2007). The greater persistence and complexity of the banding pattern after GOS Fb administration parallel the stronger and more sustained antimicrobial responses induced by this α-(1→3)-glucooligosaccharide.

Furthermore, at the transcript level, both GOS Fb and GOS Ls induced a broad but gene- and time-dependent response relative to the time-matched glucose controls. *Gallerimycin* showed the strongest transcriptional response to GOS Fb, with mean log₂FC values of 3.98 and 4.08 at 5 and 8 h, respectively. *Cecropin* was consistently upregulated by both preparations, whereas *galiomicin* displayed a more transient response that persisted at 8 h only after GOS Fb administration. More moderate increases were observed for the transcript signal assigned to *Pro1, Pro2* and *AN1*. By contrast, *lysozyme* expression decreased after GOS Fb administration and remained close to the control level after GOS Ls injection. Overall, GOS Fb elicited a stronger and more sustained transcriptional activation of AMP genes, whereas the response to GOS Ls was more selective and transient. The preferential induction of *gallerimycin*, *galiomicin*, and *cecropin* observed in the present study is consistent with our previous evidence that fungal conidia and cell-wall α-1,3-glucan can induce AMP gene expression in *G. mellonella* (Stączek et al., 2021). We demonstrated that native α-1,3-glucan from *A. niger* increased *galiomicin* and *gallerimycin* expression approximately 4.5- and 3-fold, respectively, while *cecropin* expression increased more moderately (Stączek et al., 2021). The stronger responses elicited by GOS Fb and GOS Ls, particularly the pronounced and persistent induction of *gallerimycin* by GOS Fb, indicate that the magnitude and duration of this activity depend on the fungal source of the GOS. The strong induction of *gallerimycin* is biologically plausible because this gene encodes an inducible, cysteine-rich, defensin-like peptide with activity against filamentous fungi (Schuhmann et al., 2003). *Galiomicin* encodes *Galleria* defensin, which also exhibits antifungal activity (Lee et al., 2004; Cytryńska et al., 2007). Previous studies showed that exposure to yeasts, glucan or laminarin increased the expression of both genes and enhanced larval resistance to subsequent *C. albicans* infection (Bergin et al., 2006). Moreover, the magnitude of *gallerimycin* and *galiomicin* induction was found to depend on the virulence of the infecting *Candida* species (Dekkerová-Chupáčová et al., 2018). Similarly, *Beauveria bassiana* infection induced *gallerimycin* and *galiomicin* expression followed by the appearance of antifungal activity in *G. mellonella* haemolymph (Wojda et al., 2009). Thus, their induction by GOS Fb and GOS Ls supports the interpretation that these α-(1→3)-glucan-derived glucooligosaccharides are perceived as fungal-associated immune stimuli. The simultaneous induction of *cecropin* gene expression and the transcript assigned collectively to *Pro1, Pro2* and *AN1* indicates that the response was not restricted to antifungal defensin-type peptides. Previous peptidomic studies identified cecropins, proline-rich peptides, anionic peptides and lysozyme in the immune haemolymph of *G. mellonella* and demonstrated that their abundance depends on the type of microbial challenge (Cytryńska et al., 2007; Brown et al., 2009; Mak et al., 2010). In contrast to the other AMP genes, *lysozyme* was down-regulated after GOS Fb injection and remained close to the glucose-control level after GOS Ls administration. Other fungal-derived preparations enhanced *lysozyme* expression, e.g., in *G. mellonella* infected with *C. albicans*, treatment with an aqueous extract of *Cordyceps militaris* increased fat-body *lysozyme* gene expression approximately 4.4-fold at 1 h and 6.8-fold at 48 h relative to infected, untreated larvae (Eiamthaworn et al., 2024). Collectively, these results indicate that GOS Fb and GOS Ls induce a selective, fungal source-dependent antimicrobial programme rather than a uniform increase in all humoral immune effectors in *G. mellonella*.

The transcriptional patterns described above are broadly consistent with, and may explain, the changes observed in circulating peptide levels and functional haemolymph activity. Analysis of the haemolymph collected 24 h after injection showed that both GOS Fb and GOS Ls induced a broad, statistically supported increase in the relative levels of haemolymph peptides: six of the seven analysed peptides (Pro1, AN1, defensin-like peptide, lysozyme, galiomicin and Pro2) were significantly elevated after administration of both preparations. This 24 h increase in peptide abundance follows the 5-8 h increase in the corresponding transcripts, mirroring the temporal sequence we previously described for native *A. niger* α-(1→3)-glucan, where induction of *galiomicin* and *gallerimycin* transcripts at 5 h was followed by increased levels of several defence peptides in the haemolymph 24 h later (Stączek et al., 2021), and consistent with the time usually required for translation, processing and secretion of newly synthesised AMPs into the haemolymph. This coordinated response is in agreement with peptidomic and chromatographic studies demonstrating the simultaneous induction of multiple AMP families in *G. mellonella* and showing that haemolymph peptide profiles depend on the nature and dose of the immunogen (Cytryńska et al., 2007; Brown et al., 2009; Mak et al., 2010; Mowlds et al., 2010; Andrejko et al., 2021).

One apparent exception to this pattern was lysozyme: although its transcript level was slightly reduced after GOS Fb injection at both 5 h and 8 h, the relative abundance of lysozyme in the haemolymph was among the most strongly increased at 24 h, and haemolymph lysozyme activity was likewise elevated from 24 h onward at the 50 µg dose. This discrepancy may reflect the constitutive presence of lysozyme in *G. mellonella* haemolymph and its distribution between the fat body, haemocytes and cell-free haemolymph. Because its abundance and enzymatic activity in these tissues can change over time after immune challenge, the lysozyme level and activity measured at 24 h may not directly mirror transcript levels measured at 5 h and 8 h (Andrejko et al., 2008; Sowa-Jasiłek et al., 2014; Pereira et al., 2018).

Taken together, the results indicate that fungal α-(1→3)-glucan-derived glucooligosaccharides can be recognised by *G. mellonella* immune system, the consequence of which is activation of the humoral immune response. GOS Fb and GOS Ls, both from polypore Basidiomycetes, were more potent immunomodulators than GOS An, obtained from the ascomycete mould *A. niger*. GOS An elicited only a transient antibacterial and PO response, never induced detectable antifungal activity, and was therefore not included in the gene-expression and peptide-level analyses.

The most direct evidence for the biological relevance of these changes came from the survival assay, in which pre-treatment with GOS Fb markedly delayed mortality of *G. mellonella* larvae after challenge with the opportunistic pathogen *C. albicans*. The magnitude of protection - full survival at 24 h and roughly 50% survival extended to 54-68 h post-infection, compared with complete mortality by 60 h in glucose-treated controls - together with the greater mobility of GOS Fb-primed larvae, indicates that the changes documented at the biochemical and molecular level (elevated antibacterial, antifungal and lysozyme activity, AMP gene induction, expanded low-molecular-mass peptide repertoire) translate into a physiologically meaningful improvement in host fitness. A protection against fungal challenge has been reported in *G. mellonella* following pre-exposure to a non-lethal dose or heat-killed *C. albicans* cells and was associated with changes in cellular and humoral immune effectors (Bergin et al., 2006; Vertyporokh et al., 2019; Sheehan et al., 2021). Similarly, pre-exposure to glucan or laminarin protected larvae against a subsequent lethal *C. albicans* challenge, while β-glucan inoculation increased survival in a dose-dependent manner and induced cellular and humoral immune responses (Bergin et al., 2006; Mowlds et al., 2010). Our results extend these observations by showing that GOS Fb, an oligosaccharide preparation derived from fungal α-(1→3)-glucan, can likewise induce a protective state in *G. mellonella* model.

Structurally related GOS preparations have previously demonstrated antitumour and NK-cell-potentiating activities in mammalian systems (Czerwonka et al., 2019; Lemieszek et al., 2023). Together with these findings, our results suggest that fungal glucooligosaccharides can modulate immune responses across different animal taxa and identify GOS Fb as a promising candidate for further evaluation as a carbohydrate-based immunostimulant or adjuvant. The biological activity of glucans is strongly influenced by their molecular weight, linkage type, branching pattern and solubility. Therefore, the stronger responses induced by GOS Fb and GOS Ls may reflect structural features inherited from their basidiomycete sources, particularly because the abundance and fine structure of native α-(1→3)-glucan vary considerably among fungal species (Nowak et al., 2019).

Evidence from other carbohydrate oligomers indicates that their immunomodulatory activity is determined not only by monosaccharide composition but also by glycosidic linkage and degree of polymerisation. In mammalian systems, chitin oligomers are recognised by PRRs, including TLR2 (Toll-like receptor 2) and LysMD3 (Lysin-motif domain containing proteins), and the magnitude and nature of the inflammatory response also depend on oligomer size (Fuchs et al., 2018; He et al., 2021). A particularly relevant insect example is a chitin-derived hexamer, N-acetylchitohexaose, that after injection into *Bombyx mori* larvae, induced *cecropin* transcription, increased the abundance of cecropin B in the haemolymph and enhanced resistance to *Pseudomonas aeruginosa*. In contrast, shorter oligomers containing two to five residues as well as monomeric N-acetylglucosamine (GlcNAc) were inactive, indicating a chain-length threshold for immune stimulation. Moreover, structural *in silico* analysis performed by these authors resulted in identification of a putative *B. mori* N-acetylchitohexaose receptor homologous to human LysMD3 (Mikami et al., 2025). A signalling role for carbohydrate oligomers has also been demonstrated in plants. Arabinoxylan oligosaccharides and mixed-linkage β-(1→3)/(1→4)-glucan fragments act as damage- or microbe-associated molecular patterns, triggering defence signalling and increasing resistance to infection (Mélida et al., 2020; Rebaque et al., 2021). Collectively, these findings indicate that polysaccharide depolymerisation may generate short, immunologically active glucan motifs. This framework may help explain the source-dependent effects observed in the present study. Despite sharing an α-(1→3)-glucan origin, GOS An, GOS Fb and GOS Ls may differ in their distribution of oligomer lengths and/or in other structural features that influence recognition by the insect immune system. Hypothetically, the stronger activity of GOS Fb and GOS Ls could therefore reflect a greater abundance of immunologically active structures. Future studies should therefore combine activity-guided fractionation and high-resolution structural characterisation of the fungal α-(1→3)-glucan-derived GOSs with receptor-binding and loss-of-function analyses in *G. mellonella* to identify the structural motifs and insect PRRs responsible for their recognition and activation of immune response, define the downstream signalling pathways, and determine whether specific GOS-receptor interactions confer reproducible protection against infection.

## 5. Conclusions

Alpha-(1→3)-D-glucooligosaccharides obtained by depolymerisation of fungal α-(1→3)-glucans were identified as *non-self* by *G. mellonella* immune system and modulated several components of the humoral immune response in a manner that depends strongly on their fungal origin, the administered dose and the time after injection. GOSs derived from the polypore Basidiomycetes *F. betulina* and *L. sulphureus* were markedly more potent immunostimulators than GOS derived from the ascomycete mould *A. niger*, increasing antibacterial, antifungal and lysozyme activity, inducing the *gallerimycin*, *galiomicin*, and *cecropin* gene expression, and broadly potentiating the relative levels of haemolymph antimicrobial peptides. GOS Fb, the most consistently active preparation, also conferred significant protection against a subsequent lethal *C. albicans* infection, providing direct, whole-organism evidence that fungal α-(1→3)-glucan-derived GOSs can act as immune-stimulating agents. These findings extend the PAMP status previously established for native *A. niger* α-(1→3)-glucan to a broader family of fungal α-(1→3)-D-glucooligosaccharides, identify fungal source as a key determinant of their immunomodulatory potential, and position Basidiomycete-derived GOS, and GOS Fb in particular, as promising candidates for further development as carbohydrate-based immunostimulants.

## Supporting information

Staczek et al. Supplementary materials.zip

## Acknowledgements

This study was conducted as part of a project funded by the Institute of Biological Sciences, Maria Curie-Skłodowska University, Lublin, Poland (project No. MN/2024/5).

