## Supplementary material for "Source-dependent immunomodulatory effects of fungal α-(1→3)-glucan-derived oligosaccharides in *Galleria mellonella*": Staczek et al. Supplementary materials.zip: Staczek et al. Supplementary materials.pdf

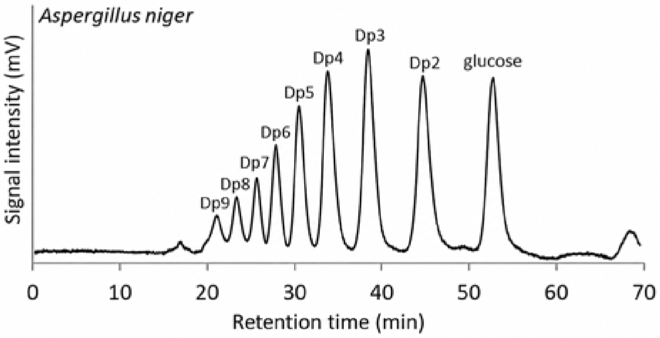


| Sugars (%) | | | | | | | | | |
|---|---|---|---|---|---|---|---|---|---|
| **Glc** | **Dp2** | **Dp3** | **Dp4** | **Dp5** | **Dp6** | **Dp7** | **Dp8** | **Dp9** | **>Dp9** |
| 18.7 | 18.9 | 19.4 | 16.2 | 12.1 | 7.8 | 4.1 | 1.6 | 0.5 | 0.8 |

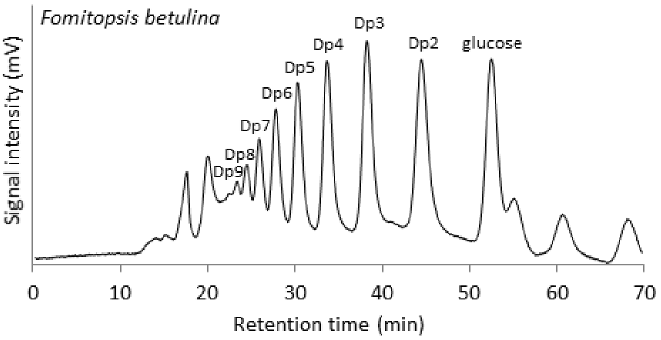


| Sugars (%) | | | | | | | | | |
|---|---|---|---|---|---|---|---|---|---|
| **Glc** | **Dp2** | **Dp3** | **Dp4** | **Dp5** | **Dp6** | **Dp7** | **Dp8** | **Dp9** | **>Dp9** |
| 18.6 | 18.7 | 18.8 | 16.1 | 11.7 | 7.6 | 4.1 | 1.5 | 0.4 | 2.5 |

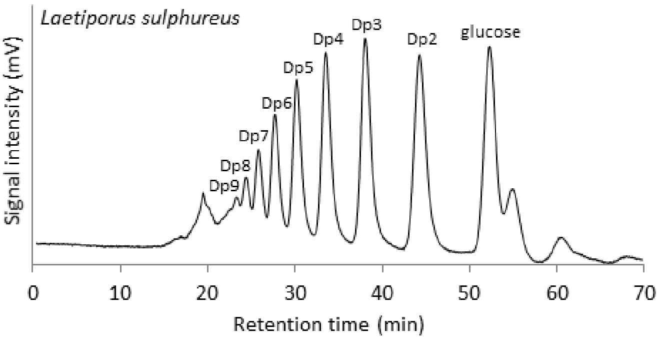


| Sugars (%) | | | | | | | | | |
|---|---|---|---|---|---|---|---|---|---|
| **Glc** | **Dp2** | **Dp3** | **Dp4** | **Dp5** | **Dp6** | **Dp7** | **Dp8** | **Dp9** | **>Dp9** |
| 18.8 | 18.9 | 20.1 | 15.8 | 11.8 | 7.3 | 3.7 | 1.4 | 0.4 | 1.8 |

**Supplementary Figure S1**. **High performance liquid chromatography (HPLC) profiles of α-(1→3)-d-glucooligosaccharides obtained via the acid hydrolysis of α-(1→3)-d-glucans from various fungi.** In the abbreviation Dpn, “n” represents the degree of polymerization (Dp). Dp2 – Dp9: α-(1→3)-d-glucooligosaccharides with a Dp of 2 to 9, >Dp9: α-(1→3)-d-glucooligosaccharides witha Dp more than 9, Glc - glucose.

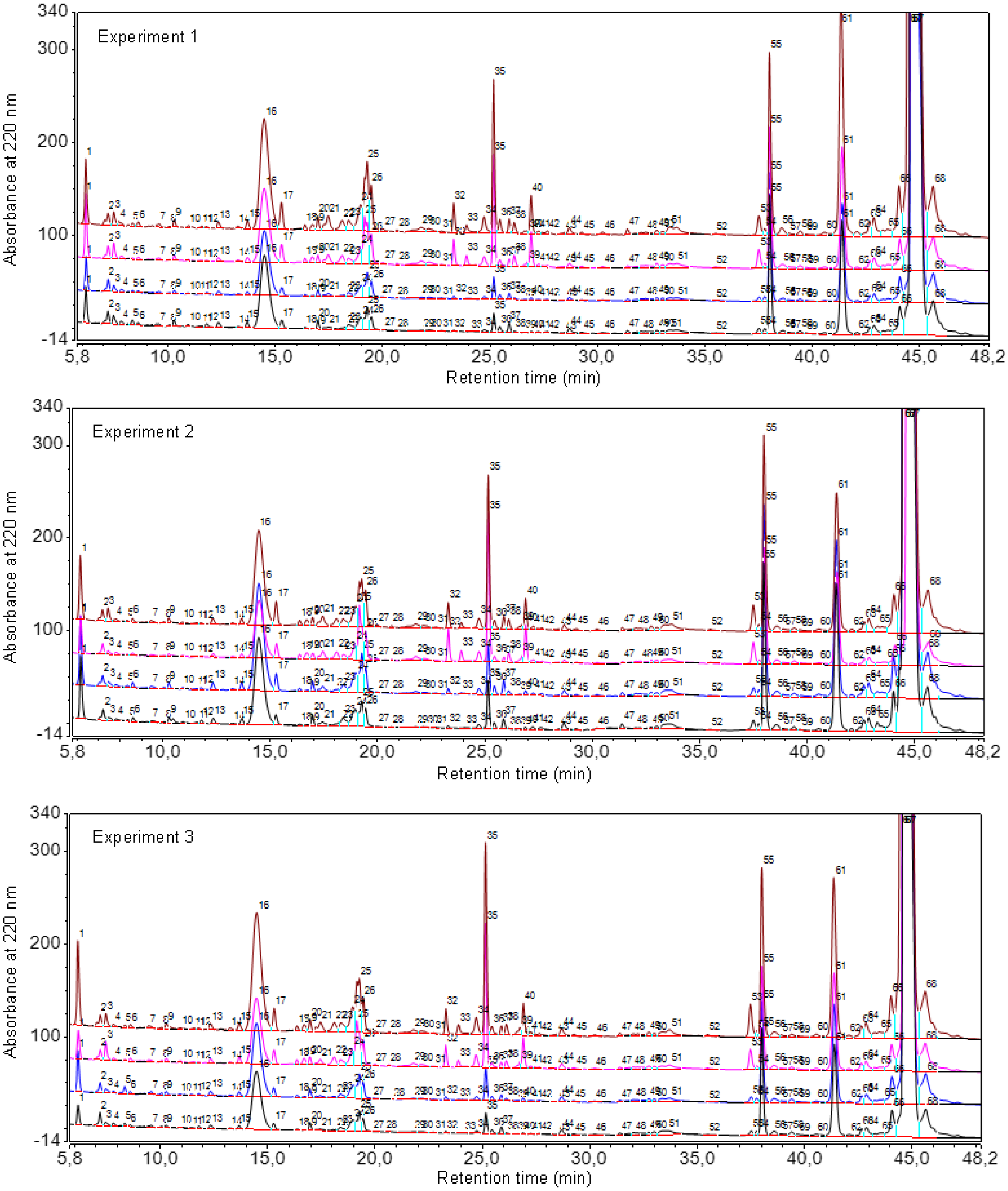


**Supplementary Figure S2. HPLC chromatograms showing the separation of peptides and proteins from haemolymph extracts of *G. mellonella* larvae treated with different fungal GOSs.** Black chromatogram: untreated larvae (control), blue: larvae injected with glucose, magenta: larvae injected with *F. betulina* GOSs, and brown: larvae injected with *L. sulphureus* GOSs. The areas under the consecutively numbered peaks were used to determine the relative levels of particular compounds in each haemolymph, presented at Figures 7 and 8. The figure illustrates chromatograms from three independent experiments.

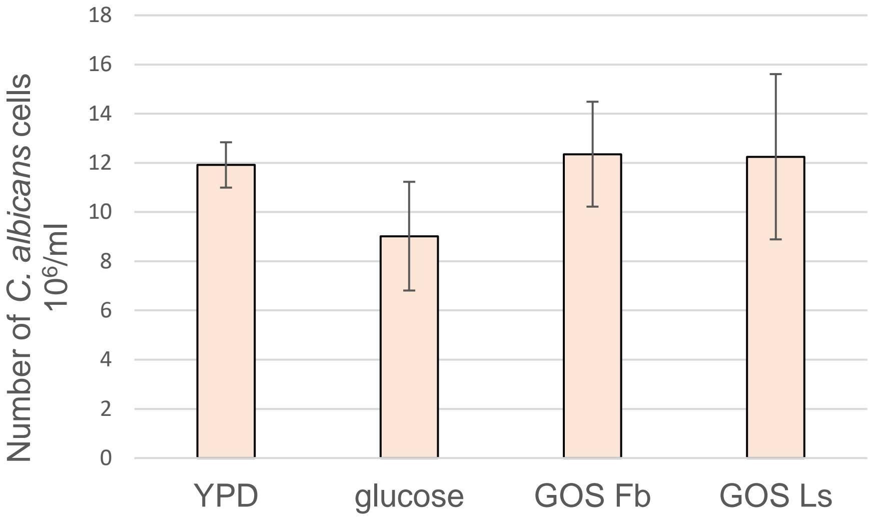


**Supplementary Figure S3. The effect of glucose, GOS Fb and GOS Ls on *Candida albicans* growth *in vitro*.** *C. albicans* cells ($2.5 \times 10^5$ cells per sample) were incubated for 24 h at 37°C in YPD medium without or in the presence of glucose (10 µg), GOS Fb (50 µg) or GOS Ls (50 µg). Viable-cell concentrations were determined by serial dilution and colony counting on solid YPD medium and are expressed as CFU/mL of the original incubation mixture. Data represent the mean ± SD from three independent experiments. No significant differences were detected among the groups.

**Supplementary Table S1**. **Summary of methylation analysis of α-(1→3)-D-glucans isolated from cell wall of fungi.**

| Species | Bond | Feature | Ratio (%)[a] | Literature |
| --- | --- | --- | --- | --- |
| *A. niger* | →3)-Glc*p*-(1→ | α-(1→3)-bond | 91.3 | Wiater et al. (2015)[b] |
| | →4)-Glc*p*-(1→ | α-(1→4)-bond | 7.2 | |
| | →3,4)-Glc*p*-(1→ | Branching site | 0.5 | |
| | →3,6)-Glc*p*-(1→ | Branching site | 0.5 | |
| *F. betulina* (formerly *P. betulinus*) | Glc*p*-(1→ | Non-reducing end | 3.3 | Wiater et al. (2011)[c] |
| | →3)-Glc*p*-(1→ | α-(1→3)-bond | 84.6 | |
| | →4)-Glc*p*-(1→ | α-(1→4)-bond | 6.0 | |
| | →3,6)-Glc*p*-(1→ | Branching site | 1.9 | |
| | →4,6)-Glc*p*-(1→ | Branching site | 4.2 | |
| *L. sulphureus* | Glc*p*-(1→ | Non-reducing end | 3.3 | Wiater et al. (2011)[c] |
| | →3)-Glc*p*-(1→ | α-(1→3)-bond | 91.2 | |
| | →4)-Glc*p*-(1→ | α-(1→4)-bond | 3.0 | |
| | →3,6)-Glc*p*-(1→ | Branching site | 1.5 | |
| | →4,6)-Glc*p*-(1→ | Branching site | 1.0 | |

[a]Calculated from peak areas measured as alditol acetates by GC-MS.

[b]Wiater A, Paduch R, Choma A, Sylwia S, Pleszczynska M, Tomczyk M, Locatelli M, Janusz S. (1→3)-α-D-Glucans from Aspergillus spp.: Structural Characterization and Biological Study on their Carboxymethylated Derivatives. Curr Drug Targets. 2015, 16(13):1488-94. doi: 10.2174/1389450116666150120105133.

[c]Wiater A, Paduch R, Pleszczyńska M, Próchniak K, Choma A, Kandefer-Szerszeń M, Szczodrak J. α-(1 → 3)-D-glucans from fruiting bodies of selected macromycetes fungi and the biological activity of their carboxymethylated products. Biotechnol Lett. 2011, 33(4):787-95. doi: 10.1007/s10529-010-0502-7.
