## Supplementary material for "Source-dependent immunomodulatory effects of fungal α-(1→3)-glucan-derived oligosaccharides in *Galleria mellonella*": Staczek et al. Supplementary materials.zip: Staczek et al. Supplementary Table S2.pdf

| Peak No. | Retention time repetition 1 (min) | Non-injected larvae | | | | |
|---|---|---|---|---|---|---|
| | | Peak area | | | mean | SD |
| | | 1 | 2 | 3 | | |
| 1 | 6,16 | 8,0332 | 2,4317 | 4,847 | 5,10 | 2,81 |
| 2 | 7,213 | 2,0693 | 2,0354 | 2,1161 | 2,07 | 0,04 |
| 3 | 7,47 | 0,769 | 0,7554 | 1,4261 | 0,98 | 0,38 |
| 4 | 7,82 | 0,5395 | 0,5648 | 0,5813 | 0,56 | 0,02 |
| 5 | 8,357 | 0,36 | 0,5694 | 0,7556 | 0,56 | 0,20 |
| 6 | 8,607 | 0,669 | 0,2895 | 0,3682 | 0,44 | 0,20 |
| 7 | 9,467 | 0,4817 | 0,4747 | 0,5394 | 0,50 | 0,04 |
| 8 | 10,067 | 0,1653 | 0,2111 | 0,2138 | 0,20 | 0,03 |
| 9 | 10,283 | 0,7184 | 0,387 | 0,8418 | 0,65 | 0,24 |
| 10 | 10,92 | 0,2418 | 0,1352 | 0,3058 | 0,23 | 0,09 |
| 11 | 11,58 | 0,2252 | 0,1407 | 0,2557 | 0,21 | 0,06 |
| 12 | 11,787 | 0,5343 | 0,3181 | 0,5338 | 0,46 | 0,12 |
| 13 | 12,333 | 0,9537 | 0,6121 | 0,8494 | 0,81 | 0,18 |
| 14 | 13,23 | 0,2674 | 0,1817 | 0,2845 | 0,24 | 0,06 |
| 15 | 13,67 | 1,0477 | 0,5677 | 1,0042 | 0,87 | 0,27 |
| 16 | 14,46 | 46,9795 | 31,0267 | 39,0165 | 39,01 | 7,98 |
| 17 | 15,26 | 1,9392 | 1,125 | 1,4721 | 1,51 | 0,41 |
| 18 | 16,367 | 0,2604 | 0,1825 | 0,3004 | 0,25 | 0,06 |
| 19 | 16,737 | 0,2439 | 0,1103 | 0,145 | 0,17 | 0,07 |
| 20 | 16,96 | 1,4454 | 1,0399 | 1,2086 | 1,23 | 0,20 |
| 21 | 17,433 | 1,5605 | 0,6539 | 1,023 | 1,08 | 0,46 |
| 22 | 18,257 | 1,2198 | 0,5209 | 0,8644 | 0,87 | 0,35 |
| 23 | 18,383 | 2,8131 | 1,037 | 1,7808 | 1,88 | 0,89 |
| 24 | 18,957 | 5,1214 | 3,5317 | 3,7644 | 4,14 | 0,86 |
| 25 | 19,263 | 5,9756 | 4,5421 | 5,0502 | 5,19 | 0,73 |
| 26 | 19,437 | 3,0042 | 2,1411 | 2,3753 | 2,51 | 0,45 |
| 27 | 19,983 | 0,1143 | 0,0851 | 0,1218 | 0,11 | 0,02 |
| 28 | 20,643 | 0,0284 | 0,0046 | 0,0453 | 0,03 | 0,02 |
| 29 | 21,753 | 0,417 | 0,2706 | 0,2542 | 0,31 | 0,09 |
| 30 | 22,277 | 0,305 | 0,291 | 0,3779 | 0,32 | 0,05 |
| 31 | 22,703 | 0,1946 | 0,1008 | 0,1581 | 0,15 | 0,05 |
| 32 | 23,283 | 0,2692 | 0,195 | 0,1585 | 0,21 | 0,06 |
| 33 | 24,063 | 0,2297 | 0,0809 | 0,1179 | 0,14 | 0,08 |
| 34 | 24,707 | 0,894 | 0,5079 | 0,4521 | 0,62 | 0,24 |
| 35 | 25,143 | 6,4186 | 2,7735 | 2,5435 | 3,91 | 2,17 |
| 36 | 25,43 | 0,9739 | 0,5697 | 0,8369 | 0,79 | 0,21 |
| 37 | 25,867 | 1,4885 | 0,9977 | 1,3425 | 1,28 | 0,25 |
| 38 | 26,093 | 0,1682 | 0,1312 | 0,1931 | 0,16 | 0,03 |
| 39 | 26,58 | 0,1813 | 0,091 | 0,0615 | 0,11 | 0,06 |
| 40 | 26,88 | 0,3336 | 0,1774 | 0,1648 | 0,23 | 0,09 |
| 41 | 27,217 | 0,556 | 0,1877 | 0,2073 | 0,32 | 0,21 |
| 42 | 27,63 | 0,5114 | 0,1972 | 0,2902 | 0,33 | 0,16 |
| 43 | 28,443 | 0,1417 | 0,0729 | 0,0626 | 0,09 | 0,04 |
| 44 | 28,667 | 1,4994 | 0,983 | 1,0491 | 1,18 | 0,28 |
| 45 | 29,24 | 0,2707 | 0,2077 | 0,2299 | 0,24 | 0,03 |
| 46 | 30,217 | 0,2436 | 0,1994 | 0,2638 | 0,24 | 0,03 |
| 47 | 31,377 | 0,7182 | 0,4044 | 0,5572 | 0,56 | 0,16 |
| 48 | 32,027 | 0,2274 | 0,9435 | 0,9938 | 0,72 | 0,43 |
| 49 | 32,733 | 0,2746 | 0,5459 | 0,6222 | 0,48 | 0,18 |
| 50 | 33,003 | 0,5338 | 0,7174 | 0,6446 | 0,63 | 0,09 |
| 51 | 33,52 | 4,0321 | 3,4768 | 2,9966 | 3,50 | 0,52 |
| 52 | 35,487 | 0,1958 | 0,1099 | 0,1577 | 0,15 | 0,04 |
| 53 | 37,503 | 2,0259 | 1,0053 | 1,2188 | 1,42 | 0,54 |
| 54 | 37,757 | 0,96 | 0,7311 | 0,8948 | 0,86 | 0,12 |
| 55 | 37,987 | 26,0387 | 16,4119 | 21,2058 | 21,22 | 4,81 |
| 56 | 38,56 | 1,8601 | 1,4988 | 1,1769 | 1,51 | 0,34 |
| 57 | 38,89 | 0,5696 | 0,8058 | 0,6438 | 0,67 | 0,12 |
| 58 | 39,397 | 0,9621 | 1,1206 | 0,9198 | 1,00 | 0,11 |
| 59 | 39,683 | 0,3561 | 0,836 | 0,502 | 0,56 | 0,25 |
| 60 | 40,553 | 0,6412 | 0,7727 | 0,5511 | 0,66 | 0,11 |
| 61 | 41,36 | 37,102 | 23,218 | 28,1173 | 29,48 | 7,04 |
| 62 | 42,073 | 0,6724 | 0,6359 | 0,5906 | 0,63 | 0,04 |
| 63 | 42,65 | 2,794 | 1,7513 | 1,7567 | 2,10 | 0,60 |
| 64 | 42,863 | 3,3654 | 2,5879 | 2,6234 | 2,86 | 0,44 |
| 65 | 43,283 | 3,6573 | 2,025 | 2,5829 | 2,76 | 0,83 |
| 66 | 44,033 | 9,3802 | 7,1038 | 8,1172 | 8,20 | 1,14 |
| 67 | 44,517 | 667,338 | 412,0557 | 497,3603 | 525,58 | 129,96 |
| 68 | 45,617 | 22,6276 | 13,629 | 18,5984 | 18,29 | 4,51 |

| Peak No. | Retention time repetition 1 (min) | Glucose-injected larvae | | | | |
|---|---|---|---|---|---|---|
| | | Peak area | | | mean | SD |
| | | 1 | 2 | 3 | | |
| 1 | 6,147 | 8,705 | 5,0867 | 4,222 | 6,00 | 2,38 |
| 2 | 7,19 | 2,2453 | 1,696 | 1,9101 | 1,95 | 0,28 |
| 3 | 7,45 | 1,0476 | 0,8812 | 1,059 | 1,00 | 0,10 |
| 4 | 7,803 | 0,6257 | 0,3727 | 0,4719 | 0,49 | 0,13 |
| 5 | 8,34 | 0,4217 | 1,2653 | 0,3429 | 0,68 | 0,51 |
| 6 | 8,59 | 0,7697 | 0,3621 | 0,2748 | 0,47 | 0,26 |
| 7 | 9,453 | 0,5787 | 0,6691 | 0,4107 | 0,55 | 0,13 |
| 8 | 10,053 | 0,2284 | 0,3176 | 0,1217 | 0,22 | 0,10 |
| 9 | 10,267 | 0,889 | 0,5193 | 0,4281 | 0,61 | 0,24 |
| 10 | 10,913 | 0,2522 | 0,1908 | 0,1061 | 0,18 | 0,07 |
| 11 | 11,56 | 0,2016 | 0,2216 | 0,1235 | 0,18 | 0,05 |
| 12 | 11,77 | 0,3057 | 0,3487 | 0,2928 | 0,32 | 0,03 |
| 13 | 12,317 | 1,1478 | 0,7909 | 0,5666 | 0,84 | 0,29 |
| 14 | 13,237 | 0,339 | 0,2496 | 0,2434 | 0,28 | 0,05 |
| 15 | 13,657 | 1,1722 | 0,7453 | 0,5501 | 0,82 | 0,32 |
| 16 | 14,467 | 57,3899 | 39,3083 | 34,6276 | 43,78 | 12,02 |
| 17 | 15,273 | 2,9564 | 1,5817 | 1,4755 | 2,00 | 0,83 |
| 18 | 16,357 | 0,4827 | 0,3404 | 0,2307 | 0,35 | 0,13 |
| 19 | 16,74 | 0,3178 | 0,2157 | 0,1145 | 0,22 | 0,10 |
| 20 | 16,963 | 1,3862 | 1,1069 | 0,8195 | 1,10 | 0,28 |
| 21 | 17,443 | 1,7945 | 0,9324 | 0,9838 | 1,24 | 0,48 |
| 22 | 18,017 | 1,0845 | 0,7134 | 0,5733 | 0,79 | 0,26 |
| 23 | 18,39 | 2,2189 | 1,1884 | 1,1674 | 1,52 | 0,60 |
| 24 | 18,98 | 6,156 | 3,842 | 3,4633 | 4,49 | 1,46 |
| 25 | 19,263 | 8,7078 | 5,6302 | 5,3897 | 6,58 | 1,85 |
| 26 | 19,44 | 4,0825 | 2,6808 | 2,5227 | 3,10 | 0,86 |
| 27 | 19,95 | 0,2034 | 0,1088 | 0,0684 | 0,13 | 0,07 |
| 28 | 20,647 | 0,0267 | 0,0295 | 0,0186 | 0,02 | 0,01 |
| 29 | 21,77 | 1,0078 | 0,5962 | 0,4616 | 0,69 | 0,28 |
| 30 | 22,15 | 0,5242 | 0,4442 | 0,4045 | 0,46 | 0,06 |
| 31 | 22,713 | 0,2377 | 0,1119 | 0,1612 | 0,17 | 0,06 |
| 32 | 23,293 | 0,7201 | 0,4464 | 0,3248 | 0,50 | 0,20 |
| 33 | 23,883 | 0,4727 | 0,2492 | 0,1494 | 0,29 | 0,17 |
| 34 | 24,717 | 1,3931 | 0,9178 | 0,4316 | 0,91 | 0,48 |
| 35 | 25,153 | 6,7053 | 4,4374 | 2,7818 | 4,64 | 1,97 |
| 36 | 25,437 | 1,4541 | 0,7295 | 0,6388 | 0,94 | 0,45 |
| 37 | 25,873 | 2,0925 | 0,9101 | 0,8216 | 1,27 | 0,71 |
| 38 | 26,107 | 0,7384 | 0,435 | 0,2904 | 0,49 | 0,23 |
| 39 | 26,593 | 0,2775 | 0,192 | 0,1143 | 0,19 | 0,08 |
| 40 | 26,893 | 0,7164 | 0,4552 | 0,324 | 0,50 | 0,20 |
| 41 | 27,233 | 0,5513 | 0,2565 | 0,204 | 0,34 | 0,19 |
| 42 | 27,647 | 0,5244 | 0,2314 | 0,2415 | 0,33 | 0,17 |
| 43 | 28,45 | 0,1193 | 0,0883 | 0,0744 | 0,09 | 0,02 |
| 44 | 28,68 | 1,2719 | 1,0568 | 0,7173 | 1,02 | 0,28 |
| 45 | 29,257 | 0,3284 | 0,2381 | 0,2085 | 0,26 | 0,06 |
| 46 | 30,22 | 0,4019 | 0,2634 | 0,2398 | 0,30 | 0,09 |
| 47 | 31,387 | 0,7013 | 0,3966 | 0,369 | 0,49 | 0,18 |
| 48 | 32,037 | 1,1865 | 1,0568 | 1,0497 | 1,10 | 0,08 |
| 49 | 32,743 | 0,8258 | 0,6673 | 0,6524 | 0,72 | 0,10 |
| 50 | 33 | 0,7486 | 0,6443 | 0,6352 | 0,68 | 0,06 |
| 51 | 33,667 | 4,8057 | 3,0714 | 2,5787 | 3,49 | 1,17 |
| 52 | 35,493 | 0,1593 | 0,1024 | 0,121 | 0,13 | 0,03 |
| 53 | 37,513 | 1,9547 | 1,1947 | 0,9148 | 1,35 | 0,54 |
| 54 | 37,763 | 1,1012 | 0,7487 | 0,7602 | 0,87 | 0,20 |
| 55 | 37,99 | 30,7072 | 15,4065 | 19,3682 | 21,83 | 7,94 |
| 56 | 38,577 | 1,9832 | 1,4644 | 1,1898 | 1,55 | 0,40 |
| 57 | 38,897 | 0,8399 | 0,722 | 0,7065 | 0,76 | 0,07 |
| 58 | 39,4 | 1,1558 | 1,0789 | 0,8255 | 1,02 | 0,17 |
| 59 | 39,68 | 0,8048 | 0,8001 | 0,6527 | 0,75 | 0,09 |
| 60 | 40,56 | 1,1082 | 0,7181 | 0,5657 | 0,80 | 0,28 |
| 61 | 41,363 | 40,0265 | 24,9382 | 24,4406 | 29,80 | 8,86 |
| 62 | 42,083 | 0,8905 | 0,6699 | 0,5316 | 0,70 | 0,18 |
| 63 | 42,657 | 2,839 | 1,7591 | 1,5766 | 2,06 | 0,68 |
| 64 | 42,867 | 3,8201 | 2,729 | 2,0336 | 2,86 | 0,90 |
| 65 | 43,287 | 3,4836 | 2,2035 | 2,2732 | 2,65 | 0,72 |
| 66 | 44,04 | 10,3237 | 7,7408 | 6,6762 | 8,25 | 1,88 |
| 67 | 44,513 | 699,8119 | 451,6867 | 413,5792 | 521,69 | 155,43 |
| 68 | 45,63 | 23,7576 | 15,9256 | 14,5113 | 18,06 | 4,98 |

| Peak No. | Retention time repetition 1 (min) | GOS Fb-injected larvae | | | | |
|---|---|---|---|---|---|---|
| | | Peak area | | | mean | SD |
| | | 1 | 2 | 3 | | |
| 1 | 6,157 | 4,5432 | 3,6512 | 7,8518 | 5,35 | 2,21 |
| 2 | 7,19 | 1,7856 | 1,9036 | 2,1147 | 1,93 | 0,17 |
| 3 | 7,443 | 0,6461 | 2,4559 | 2,1638 | 1,76 | 0,97 |
| 4 | 7,803 | 0,4777 | 0,4416 | 0,603 | 0,51 | 0,08 |
| 5 | 8,33 | 0,1597 | 0,2518 | 0,3068 | 0,24 | 0,07 |
| 6 | 8,587 | 0,4321 | 0,4511 | 0,4345 | 0,44 | 0,01 |
| 7 | 9,45 | 0,3172 | 0,4426 | 0,5902 | 0,45 | 0,14 |
| 8 | 10,053 | 0,1296 | 0,2093 | 0,1162 | 0,15 | 0,05 |
| 9 | 10,267 | 0,3627 | 0,5267 | 0,6771 | 0,52 | 0,16 |
| 10 | 10,907 | 0,2134 | 0,2575 | 0,1821 | 0,22 | 0,04 |
| 11 | 11,543 | 0,1605 | 0,1848 | 0,1658 | 0,17 | 0,01 |
| 12 | 11,78 | 0,0615 | 0,0956 | 0,1304 | 0,10 | 0,03 |
| 13 | 12,33 | 0,5489 | 0,6503 | 0,6414 | 0,61 | 0,06 |
| 14 | 13,243 | 0,2009 | 0,2943 | 0,3871 | 0,29 | 0,09 |
| 15 | 13,66 | 0,6122 | 1,0499 | 0,7852 | 0,82 | 0,22 |
| 16 | 14,47 | 30,9918 | 35,1887 | 39,536 | 35,24 | 4,27 |
| 17 | 15,287 | 2,5097 | 2,4068 | 3,024 | 2,65 | 0,33 |
| 18 | 16,363 | 0,6441 | 0,6391 | 0,6757 | 0,65 | 0,02 |
| 19 | 16,7 | 1,3704 | 1,2851 | 1,2699 | 1,31 | 0,05 |
| 20 | 16,97 | 0,8318 | 1,0498 | 1,1172 | 1,00 | 0,15 |
| 21 | 17,45 | 2,1865 | 1,5868 | 2,4528 | 2,08 | 0,44 |
| 22 | 18,093 | 1,9715 | 2,0966 | 2,1547 | 2,07 | 0,09 |
| 23 | 18,397 | 1,3806 | 1,5643 | 1,5714 | 1,51 | 0,11 |
| 24 | 18,95 | 3,9287 | 4,1024 | 4,1199 | 4,05 | 0,11 |
| 25 | 19,143 | 12,0731 | 10,7382 | 12,4633 | 11,76 | 0,90 |
| 26 | 19,443 | 4,766 | 4,191 | 4,7873 | 4,58 | 0,34 |
| 27 | 19,98 | 0,3381 | 0,3159 | 0,3846 | 0,35 | 0,04 |
| 28 | 20,653 | 0,138 | 0,1938 | 0,1679 | 0,17 | 0,03 |
| 29 | 21,77 | 2,1366 | 1,6327 | 2,0717 | 1,95 | 0,27 |
| 30 | 22,16 | 0,9107 | 0,8667 | 1,1944 | 0,99 | 0,18 |
| 31 | 22,727 | 0,1575 | 0,1493 | 0,1789 | 0,16 | 0,02 |
| 32 | 23,293 | 3,9942 | 2,7298 | 3,2595 | 3,33 | 0,63 |
| 33 | 23,887 | 1,8546 | 1,2789 | 1,8254 | 1,65 | 0,32 |
| 34 | 24,72 | 2,2257 | 2,6641 | 2,1102 | 2,33 | 0,29 |
| 35 | 25,15 | 19,4824 | 18,4928 | 14,2796 | 17,42 | 2,76 |
| 36 | 25,44 | 1,052 | 0,8875 | 1,0891 | 1,01 | 0,11 |
| 37 | 25,883 | 0,7373 | 0,8397 | 1,0415 | 0,87 | 0,15 |
| 38 | 26,11 | 1,4148 | 1,0839 | 1,67 | 1,39 | 0,29 |
| 39 | 26,737 | 1,2726 | 1,1781 | 0,9503 | 1,13 | 0,17 |
| 40 | 26,9 | 5,248 | 4,2988 | 4,8624 | 4,80 | 0,48 |
| 41 | 27,253 | 0,7005 | 0,5448 | 0,6547 | 0,63 | 0,08 |
| 42 | 27,66 | 0,495 | 0,3837 | 0,5405 | 0,47 | 0,08 |
| 43 | 28,437 | 0,2797 | 0,2364 | 0,2937 | 0,27 | 0,03 |
| 44 | 28,69 | 0,7228 | 1,0695 | 0,9383 | 0,91 | 0,18 |
| 45 | 29,263 | 0,27 | 0,2723 | 0,3238 | 0,29 | 0,03 |
| 46 | 30,227 | 0,2298 | 0,2341 | 0,3322 | 0,27 | 0,06 |
| 47 | 31,4 | 0,3814 | 0,4213 | 0,4244 | 0,41 | 0,02 |
| 48 | 32,237 | 1,0757 | 1,0515 | 1,0847 | 1,07 | 0,02 |
| 49 | 32,75 | 0,6806 | 0,6655 | 0,9268 | 0,76 | 0,15 |
| 50 | 33,01 | 0,7204 | 0,6613 | 0,6657 | 0,68 | 0,03 |
| 51 | 33,657 | 3,4323 | 2,9705 | 3,5521 | 3,32 | 0,31 |
| 52 | 35,497 | 0,232 | 0,2405 | 0,2361 | 0,24 | 0,00 |
| 53 | 37,503 | 4,248 | 3,9689 | 3,5801 | 3,93 | 0,34 |
| 54 | 37,777 | 0,6688 | 0,6643 | 0,7927 | 0,71 | 0,07 |
| 55 | 38,023 | 17,7714 | 15,6851 | 21,4915 | 18,32 | 2,94 |
| 56 | 38,58 | 1,536 | 1,5198 | 1,4765 | 1,51 | 0,03 |
| 57 | 38,917 | 0,7536 | 0,594 | 0,7628 | 0,70 | 0,09 |
| 58 | 39,41 | 1,1486 | 0,8419 | 0,8708 | 0,95 | 0,17 |
| 59 | 39,697 | 0,8268 | 0,4894 | 0,6646 | 0,66 | 0,17 |
| 60 | 40,573 | 0,7726 | 0,6168 | 0,8141 | 0,73 | 0,10 |
| 61 | 41,403 | 23,2247 | 24,0612 | 30,4957 | 25,93 | 3,98 |
| 62 | 42,097 | 0,6017 | 0,5325 | 0,6971 | 0,61 | 0,08 |
| 63 | 42,68 | 1,4486 | 1,631 | 2,0129 | 1,70 | 0,29 |
| 64 | 42,89 | 2,242 | 2,5934 | 2,9479 | 2,59 | 0,35 |
| 65 | 43,67 | 1,8429 | 2,1613 | 2,5602 | 2,19 | 0,36 |
| 66 | 44,1 | 5,8708 | 7,0624 | 8,226 | 7,05 | 1,18 |
| 67 | 44,693 | 359,2586 | 421,4647 | 488,2928 | 423,01 | 64,53 |
| 68 | 45,65 | 12,0485 | 13,7961 | 16,3967 | 14,08 | 2,19 |

| Peak No. | Retention time repetition 1 (min) | GOS Ls-injected larvae | | | | |
|---|---|---|---|---|---|---|
| | | Peak area | | | mean | SD |
| | | 1 | 2 | 3 | | |
| 1 | 6,14 | 8,6462 | 10,8306 | 8,2605 | 9,25 | 1,39 |
| 2 | 7,18 | 2,122 | 2,3134 | 2,3247 | 2,25 | 0,11 |
| 3 | 7,437 | 1,8725 | 1,9441 | 1,9485 | 1,92 | 0,04 |
| 4 | 7,793 | 0,6949 | 0,6119 | 1,0014 | 0,77 | 0,21 |
| 5 | 8,32 | 0,3259 | 0,4881 | 0,5798 | 0,46 | 0,13 |
| 6 | 8,58 | 0,5927 | 0,5769 | 0,7554 | 0,64 | 0,10 |
| 7 | 9,447 | 0,5579 | 0,7234 | 0,8005 | 0,69 | 0,12 |
| 8 | 10,043 | 0,2443 | 0,2443 | 0,1508 | 0,21 | 0,05 |
| 9 | 10,26 | 0,8131 | 0,7893 | 1,0301 | 0,88 | 0,13 |
| 10 | 10,903 | 0,2738 | 0,2428 | 0,3403 | 0,29 | 0,05 |
| 11 | 11,563 | 0,2672 | 0,275 | 0,3603 | 0,30 | 0,05 |
| 12 | 11,763 | 0,1737 | 0,2318 | 0,2561 | 0,22 | 0,04 |
| 13 | 12,317 | 0,9845 | 1,0762 | 1,1424 | 1,07 | 0,08 |
| 14 | 13,24 | 0,349 | 0,4028 | 0,4435 | 0,40 | 0,05 |
| 15 | 13,66 | 1,0375 | 1,1887 | 1,2167 | 1,15 | 0,10 |
| 16 | 14,463 | 51,1693 | 62,9368 | 58,8421 | 57,65 | 5,97 |
| 17 | 15,27 | 4,1321 | 3,7016 | 4,4375 | 4,09 | 0,37 |
| 18 | 16,36 | 0,8367 | 0,7911 | 0,7427 | 0,79 | 0,05 |
| 19 | 16,697 | 1,3849 | 1,5182 | 1,1346 | 1,35 | 0,19 |
| 20 | 16,967 | 1,2036 | 1,5516 | 1,843 | 1,53 | 0,32 |
| 21 | 17,443 | 2,9778 | 2,9627 | 4,1524 | 3,36 | 0,68 |
| 22 | 18,083 | 2,272 | 2,7071 | 2,9 | 2,63 | 0,32 |
| 23 | 18,39 | 2,3202 | 3,0648 | 3,0075 | 2,80 | 0,41 |
| 24 | 18,96 | 5,6298 | 6,3452 | 7,2715 | 6,42 | 0,82 |
| 25 | 19,26 | 13,0491 | 14,9992 | 17,2542 | 15,10 | 2,10 |
| 26 | 19,44 | 5,9027 | 5,6604 | 7,448 | 6,34 | 0,97 |
| 27 | 19,993 | 0,4489 | 0,4129 | 0,6155 | 0,49 | 0,11 |
| 28 | 20,65 | 0,1986 | 0,1973 | 0,212 | 0,20 | 0,01 |
| 29 | 21,767 | 1,9115 | 1,8163 | 2,5217 | 2,08 | 0,38 |
| 30 | 22,143 | 0,8773 | 1,124 | 1,4015 | 1,13 | 0,26 |
| 31 | 22,72 | 0,266 | 0,2258 | 0,3131 | 0,27 | 0,04 |
| 32 | 23,29 | 3,1898 | 3,1578 | 3,6393 | 3,33 | 0,27 |
| 33 | 23,887 | 1,1317 | 1,836 | 1,6594 | 1,54 | 0,37 |
| 34 | 24,717 | 2,327 | 3,7383 | 3,6766 | 3,25 | 0,80 |
| 35 | 25,147 | 20,1576 | 24,9427 | 19,6468 | 21,58 | 2,92 |
| 36 | 25,44 | 1,4633 | 1,4643 | 2,1105 | 1,68 | 0,37 |
| 37 | 25,88 | 1,8029 | 1,3306 | 2,0085 | 1,71 | 0,35 |
| 38 | 26,107 | 1,5015 | 1,6107 | 1,7084 | 1,61 | 0,10 |
| 39 | 26,727 | 1,0175 | 1,5145 | 0,777 | 1,10 | 0,38 |
| 40 | 26,89 | 4,2958 | 4,5313 | 5,2804 | 4,70 | 0,51 |
| 41 | 27,247 | 0,7651 | 0,8056 | 0,6724 | 0,75 | 0,07 |
| 42 | 27,653 | 0,5889 | 0,5604 | 0,8136 | 0,65 | 0,14 |
| 43 | 28,43 | 0,2609 | 0,4074 | 0,4211 | 0,36 | 0,09 |
| 44 | 28,683 | 1,1336 | 1,6367 | 1,5215 | 1,43 | 0,26 |
| 45 | 29,257 | 0,3929 | 0,3922 | 0,5421 | 0,44 | 0,09 |
| 46 | 30,22 | 0,3935 | 0,4343 | 0,6832 | 0,50 | 0,16 |
| 47 | 31,393 | 0,6127 | 0,6127 | 0,9791 | 0,73 | 0,21 |
| 48 | 32,037 | 1,2259 | 1,1669 | 1,1537 | 1,18 | 0,04 |
| 49 | 32,747 | 0,8884 | 0,8562 | 0,9068 | 0,88 | 0,03 |
| 50 | 33,01 | 0,6263 | 0,6126 | 0,6869 | 0,64 | 0,04 |
| 51 | 33,693 | 4,7252 | 4,2107 | 5,7132 | 4,88 | 0,76 |
| 52 | 35,497 | 0,2908 | 0,3924 | 0,3133 | 0,33 | 0,05 |
| 53 | 37,5 | 5,067 | 6,2046 | 3,7609 | 5,01 | 1,22 |
| 54 | 37,767 | 0,9925 | 0,9572 | 1,0585 | 1,00 | 0,05 |
| 55 | 37,993 | 31,0327 | 26,588 | 28,3046 | 28,64 | 2,24 |
| 56 | 38,573 | 1,7428 | 1,8514 | 2,4759 | 2,02 | 0,40 |
| 57 | 38,907 | 0,8627 | 0,7469 | 0,8164 | 0,81 | 0,06 |
| 58 | 39,407 | 1,0767 | 0,8984 | 1,2999 | 1,09 | 0,20 |
| 59 | 39,687 | 0,8002 | 0,6555 | 0,7096 | 0,72 | 0,07 |
| 60 | 40,563 | 1,0308 | 1,1517 | 1,3129 | 1,17 | 0,14 |
| 61 | 41,377 | 34,9829 | 40,158 | 62,3879 | 45,84 | 14,56 |
| 62 | 42,083 | 0,8846 | 0,8227 | 1,4081 | 1,04 | 0,32 |
| 63 | 42,667 | 2,429 | 2,6104 | 3,4628 | 2,83 | 0,55 |
| 64 | 42,873 | 3,7038 | 4,1232 | 4,7087 | 4,18 | 0,50 |
| 65 | 43,3 | 3,216 | 3,3331 | 3,856 | 3,47 | 0,34 |
| 66 | 44,053 | 9,8327 | 10,6488 | 12,077 | 10,85 | 1,14 |
| 67 | 44,543 | 653,7313 | 712,4024 | 739,595 | 701,91 | 43,88 |
| 68 | 45,637 | 22,2596 | 24,4243 | 24,4297 | 23,70 | 1,25 |
